# Erucic acid–rich mustard oil induces persistent cardiac lipidosis and ventricular hypertrophy with supranormal ejection fraction in mice

**DOI:** 10.64898/2026.12.28.777073

**Authors:** Elva Wong, Meiwen Sun, Xi Qi, Martin Ambroz, Rajamanikkam Kamaraj, Brecht Attema, Petr Pavek, Deli Zhang, Sander Kersten

**Affiliations:** Division of Nutritional Sciences, Cornell University, 127 Savage Hall, Ithaca, NY 14853, USA; Human and Animal Physiology, Wageningen University, de Elst 1, 6708WW, Wageningen, the Netherlands; ^3^Laboratory of Clinical and Molecular Pharmacotherapy, Charles University, Heyrovského 1203, Hradec Kralove 500 05, Prague, Czech Republic; Nutrition, Metabolism, and Genomics group, Division of Human Nutrition and Health, Wageningen University, Stippeneng 4, 6708WE, Wageningen, the Netherlands

## Abstract

Intake of mustard oil rich in erucic acid causes cardiac lipid accumulation in rats. Here, we further examined long-term functional cardiac consequences and underlying mechanisms in mice. Mustard oil increased cardiac lipid accumulation >4-fold within 1 day, stabilizing at ∼2-fold above baseline after 2 weeks. Chronic mustard oil feeding triggered cardiac remodeling consistent with a concentric hypertrophy phenotype, characterized by increased heart weight and left ventricular wall thickness, smaller ventricular chamber, greater relative wall thickness, and abnormally elevated systolic function indices, resembling human heart failure with supernormal ejection fraction. Elevation of cardiac triglycerides by mustard oil was due to limited cardiac capacity for oxidation of erucic acid, its interference with oxidation of other fatty acids, and its poor activation of PPARα. In conclusion, induction of cardiac lipidosis by mustard oil is associated with ventricular hypertrophy and impaired ventricular function. These findings argue against relaxing restrictions on the sale of mustard oil for human consumption.

**GRAPHICAL ABSTRACT:** 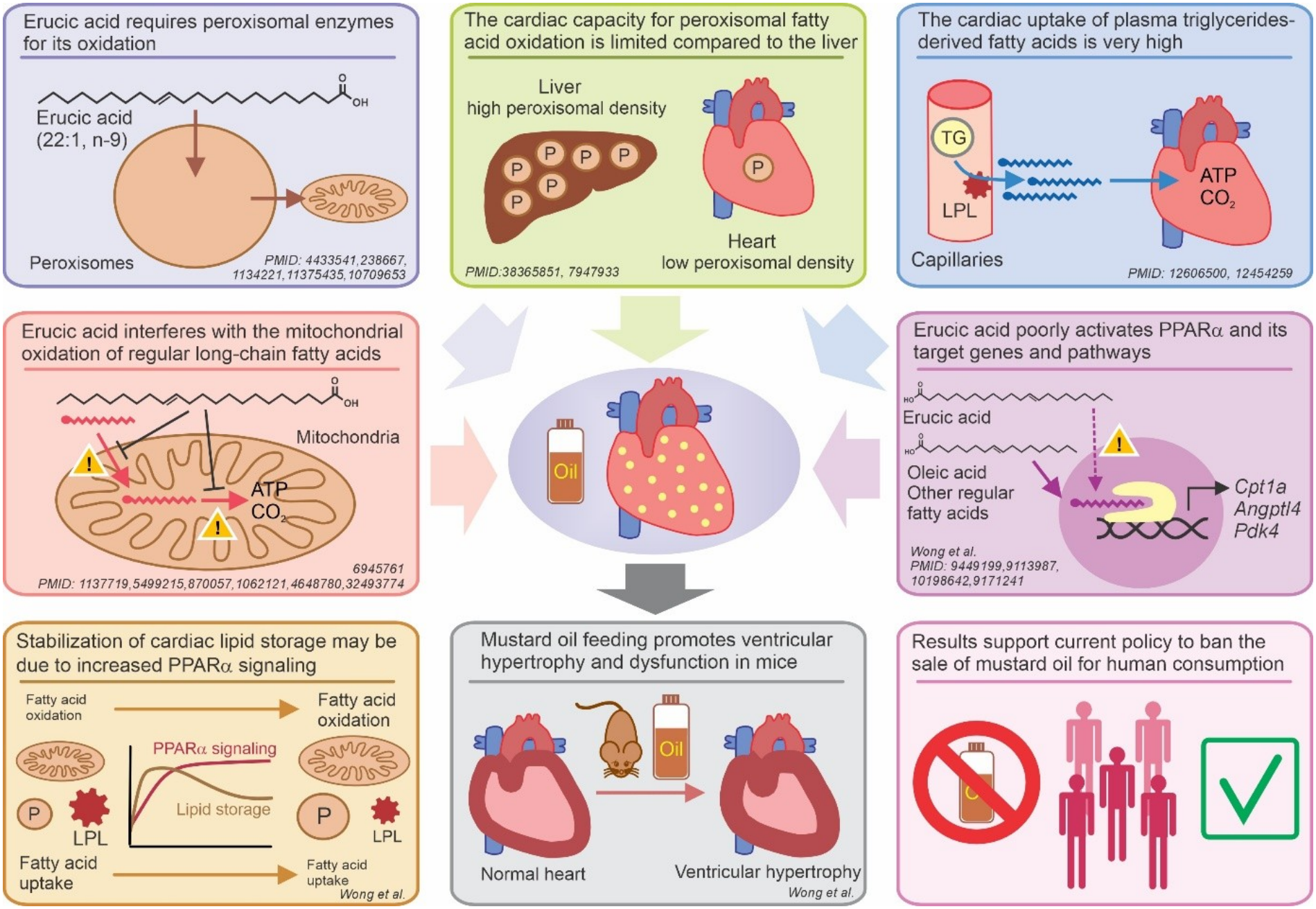

## INTRODUCTION

Fatty acids are a major component of our diet. Besides providing energy to the body, fatty acids are also important structural components and regulate a variety of biological processes. Most of the dietary fatty acids have 16-18 carbons and carry 0-2 double bonds. While all fatty acids provide the same amount of energy, different types of fatty acids vary in their regulatory properties and may differentially influence biological processes and human health.

Many fatty acids are abundant in the diets of most people, whereas the intake of certain fatty acids is coupled with the consumption of specific foods or food groups. For example, odd-chain and branched fatty acids, many of which originate from bacterial lipids in the rumen, are predominantly consumed through ruminant-derived foods, particularly dairy products and beef^1^. A highly unusual and rare monounsaturated fatty acid with 22 carbons is erucic acid. Erucic acid was named after Eruca, which describes a genus of flowering plants in the family Brassicaceae. Erucic acid is a very minor component in most vegetable oils but is highly enriched in mustard oil, which can contain up to 67% erucic acid when grown under specific environmental conditions^2–4^. Mustard oil is commonly used for cooking in Asian countries, especially in Bangladesh, Nepal, and Eastern Indian states^5–8^. Historically, erucic acid content was also high in rapeseed (canola) oil. Breeding techniques have markedly lowered the erucic acid content in contemporary rapeseed oil. By law, rapeseed oil destined for human consumption should contain less than 2% erucic acid in the US and the EU.

Studies performed in rats have linked the intake of rapeseed oil high in erucic acid to a pathological condition called myocardial lipidosis^9–14^. Myocardial lipidosis is characterized by lipid accumulation in the heart muscle. In rats, the myocardial lipidosis following rapeseed and mustard oil feeding is maximal after about one week and slowly declines thereafter^9,15,16^. In humans, myocardial lipidosis is observed in patients with (cardio)myopathic neutral lipid storage disease due to a mutation in the *PNPLA2* gene^17^. The reported association between erucic acid and myocardial lipidosis has led the FDA to mandate the labeling of mustard oil “for external use only”. The European Food Safety Authority (EFSA) has established a tolerable daily intake of 7 mg/kg body weight (bw) per day for erucic acid, which was based on a “no observed adverse effect level” of 0.7 g/kg bw per day for lipidosis in young rats and newborn piglets^18^. This intake level would easily be exceeded by the consumption of small amounts of mustard oil.

The collective evidence of studies performed 45-55 years ago indicates that the rapid onset cardiac lipidosis is most likely explained by a slow oxidation of erucic acid in the mitochondria coupled with an inhibitory effect of erucic acid on the oxidation of regular long-chain fatty acids and the limited capacity for peroxisomal β-oxidation in the heart^19^. Since then, research on erucic acid has come to an almost complete halt, leaving several remaining questions unanswered. This includes whether the myocardial lipidosis also occurs in mice, what other mechanisms besides defective fatty acid oxidation may contribute to the lipidosis, how cardiac lipid storage gradually declines, and what the long-term functional, structural, and molecular consequences of mustard oil feeding are. This investigation was set up to try to answer these questions.

## METHODS

### Mice studies

The studies in mice were either performed at Wageningen University or Cornell University, as indicated. At Wageningen University, the mice were housed at 21–22 °C in open cages under specific pathogen–free conditions with lights on between 6:00–18:00. At Cornell University, the mice were housed at 20-22 °C in Individually Ventilated Cages with lights on between 6:00-20:00.

Mice were fed a standard chow diet after weaning (Wageningen University: Taklad/Inotiv 2920; Cornell University: PicoLab® Rodent Diet 20, Diet Lab). Unless otherwise indicated, mice had ad libitum access to food and drinking water during the study. During fasting experiments, mice had ad libitum access to drinking water. To collect blood, the mice were first anesthetized with a mixture of isoflurane (1.5%), nitrous oxide (70%), and oxygen (30%), followed by blood collection into EDTA tubes via eye extraction. Mice were euthanized by exsanguination (Cornell University) or by cervical dislocation (Wageningen University), after which tissues were excised and snap-frozen in liquid nitrogen.

All animal experiments at Cornell University were performed according to the procedures approved by the Institutional Animal Care and Use Committee under protocol number 2024-0232. All animal experiments at Wageningen University were performed according to the procedures approved by the Central Committee for Animal Experimentation (CCD) (AVD10400202115283) and the Local Animal Ethics Committee of Wageningen University (2021.W-0016.005, 2021.W-0016.012).

#### Mustard oil study 1

This study was done at Wageningen University from August 2022 until January 2023 in 20 male mice on a mixed C57BL/6N and C57BL/6J background. The mice were part of a larger study involving wild-type and *Slc25a47*-/- mice^20^. Mice at 22–28 weeks of age were randomly assigned to a high-fat diet containing 45% energy from fat (modelled to D12451, Research Diets, Inc.) composed largely of either milk fat (D06022405) or mustard oil for 20 weeks (D22072703) (N = 10/group). The composition of the diets is shown in Suppl Table S1. From weaning until euthanasia, the mice were housed at 2-3 mice per cage. During the 20 weeks of high-fat feeding, food intake and body weight were recorded weekly.

#### Mustard oil study 2

This study was performed at Cornell University from April 2025 until July 2025 in 42 male mice on a C57BL/6J background. The mice were purchased from Charles River Laboratories at 8 weeks of age. At 10 weeks of age, the mice were randomly assigned to one of seven dietary exposure groups: 12-week, 6-week, 2-week, 1-week, 3-day, 1-day, and 0-day exposure to a high-fat diet containing 45% energy from fat, largely as mustard oil (D22072703, Research Diet, Inc.) (N = 6/group). Throughout the study, mice had ad libitum access to food and water and were housed three per cage.

#### Mustard oil study 3

This study was conducted at Cornell University on November 2025 in 32 male mice on C57BL/6J male mice acquired via The Jackson Laboratory. Mice were 24-weeks of age and randomly assigned to four treatment groups: 300 μL ethyl erucate (37910-77-3, MedChemExpress), 300 μL ethyl oleate (111-62-6, MedChemExpress), 300μL 0.5% carboxymethyl cellulose (CMC; C4888, Sigma-Aldrich), and 300 μL of 0.5% CMC containing 5mg WY-14643 (70730, Cayman Chemical) (N = 8/group). On the day of treatment, mice were fasted for 4 hours before receiving a single dose of the assigned treatment by oral gavage using a 20G X 38 mm curved feeding needle (AFN2038C, PetSurgical) and remained fasted for an additional 6 hours. Water was provided ad libitum throughout the fasting period. Mice were individually housed beginning 2 weeks before treatment until euthanasia.

#### Mustard oil study 4

This study was done at Wageningen University from April 2026 until September 2026 in 36 male mice on a C57BL/6J background. The mice were acquired via Envigo at 3-4 weeks of age. At 10 weeks of age, the mice were randomly assigned to chow (Teklad/Inotiv 2920) or a high-fat diet containing 45% energy from fat (modelled to D12451, Research Diets, Inc.) composed largely of either milk fat (D06022405) or mustard oil for 20 weeks (D22072703) (N = 12/group). At 18 weeks of age, all mice underwent transthoracic echocardiography for about 45 minutes under sevoflurane anesthesia. The mice were returned to their cage after the procedure and euthanized at 20 weeks. During the 20 weeks of high-fat feeding, food intake and body weight were recorded weekly.

### Cell culture studies

#### Erucic acid study 1

H9c2 rat cardiomyoblasts (CRL-1446, ATCC), derived from embryonic rat ventricular tissue, were maintained in high-glucose DMEM (11965092, Gibco) supplemented with 10% fetal bovine serum (FBS; 1600044, Gibco) and 1% penicillin/streptomycin (P/S; 15140122, Gibco) at 37°C in a humidified atmosphere containing 5% CO_2_. To maintain cells in the proliferative state, cells were grown to approximately 80% confluence and then subcultured. For differentiation, cells at 50% confluence were switched to high-glucose DMEM supplemented with 1% FBS, 1 μM all-trans retinoic acid (68-26-8, Thermo Scientific Chemicals), and 1% P/S for 5 days, with the differentiation medium changed every 2 days. Undifferentiated and differentiated H9c2 cells at passages 8–9 were used for fatty acid experiments under both high-glucose (4.5 g/L) and low-glucose (1 g/L) conditions using DMEM (11965092, Gibco and SH30021.01, Cytiva, HyClone). Cells were exposed to 500 μM erucic acid (E3385, Sigma-Aldrich), 500 μM oleic acid (O1383, Sigma-Aldrich), 500 μM palmitic acid (P0500, Sigma-Aldrich), and control for 24 hours. Fatty acids were dissolved in 100% ethanol, neutralized with potassium hydroxide (KOH), and subsequently prepared in fatty acid-free bovine serum albumin (FA-free BSA; A6003, Sigma-Aldrich) at a consistent 3.5:1 molar ratio of fatty acid to FA-free BSA[DZ4.1] across all treatment groups.

#### Erucic acid study 2

AC16 human cardiomyocytes (CRL-3568, ATCC) derived from adult human ventricular tissue were maintained in DMEM/F12 (11320033, Gibco) supplemented with 12.5% FBS and 1% P/S. For differentiation, cells at 50% were switched to DMEM/F12 supplemented with 2% horse serum (16050130, Gibco) and 1X insulin-transferrin-selenium (41400045, Gibco) for 24 hours^21,22^. Undifferentiated and differentiated AC16 cells at passages 8–9 were used for fatty acid experiments under both high-glucose (3.5 g/L) and low-glucose (1 g/L) conditions in DMEM/F12 (PM150324, ProCell System), supplemented with glucose solution (A24940-01, Gibco). Cells were treated with 200 μM erucic acid, 200 μM oleic acid, 200 μM palmitic acid, or control for 24 hours. Fatty acids were prepared as described above.

### RNA isolation, qPCR, and transcriptomics

To isolate RNA, tissues or cells were homogenized using TRIzol Reagent (15-596-026, Invitrogen) using a Qiagen Tissue Lyser III (9003240, Qiagen) with 5mm stainless steel beads for two 30-s cycles at 30 Hz or by repeated pipetting. RNA was purified using EconoSpin columns (1920-250, Epoch) and Buffer RPE (1018013, Qiagen). RNA concentrations were assessed using a NanoDrop One spectrophotometer (ND-ONE-W, Thermo Scientific). RNA was reverse-transcribed using qScript cDNA Supermix (95048, Quantabio). Quantitative PCR analysis was performed using a QuantStudio 6 Pro Real-Time PCR system (A43161, Applied Biosystems) with PerfeCTa SYBR Green FastMix ROX (95073, Quantabio). Primer sequences used for gene expression analysis in H9c2 cells are listed below.

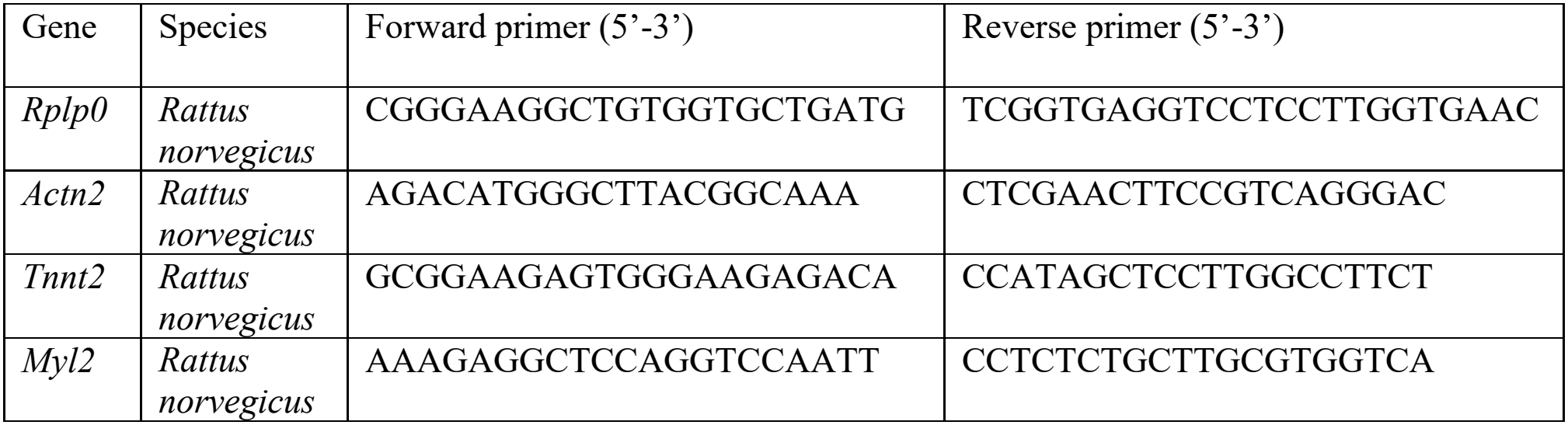

RNA-seq for mustard oil study 1 was performed by BGI Genomics, while mustard oil study 2 was performed by Innomics Inc. All other transcriptomic analyses were conducted by Plasmidsaurus, Inc. For mustard oil studies 1 and 2, RNA integrity was assessed using Agilent Tapestation 4200 (Agilent), and samples with an RNA integrity number (RIN) > 7.0 were used for library preparation, with 200 ng of total RNA as input. RNA-seq libraries were prepared using the DNBSEQ Fast RNA Library Prep Set (Complete Genomics, Inc.) and sequenced on the DNBSEQ-G400 platform (MGI Tech) using paired-end 150 bp sequencing, with approximately 20 million reads per sample. Raw reads were quality-filtered using SOAPnuke (v2.1.9) to remove adapter sequences and low-quality reads.

For samples processed by Plasmidsaurus, RNA quality was assessed using a Qubit 4 fluorometer with the Qubit RNA IQ assay kit (Q33226 and Q33222, Invitrogen). RNA samples with quality and integrity (IQ) score > 8 were used for transcriptomic analysis. RNA-seq libraries were prepared by Plasmidsaurus, Inc. using a 3’-end counting workflow with unique molecular identifiers (UMIs). Libraries were sequenced on the Illumina NovaSeq X Plus platform (20084804, Illumina) using asymmetric paired-end sequencing.

RNA-seq data quality was assessed using Preseq (v3.2.0), FastQC (v0.13.0), fastp (v1.3.7), RSeQC (v5.0.5), Picard (v3.5.0), and Samtools (v1.24), with results summarized by MultiQC (v1.35). Sequencing reads were demultiplexed, quality-filtered, trimmed, and aligned to the reference genome using STAR (v2.7.11b). Reads were aligned to the *Mus musculus* GRCm39 (release M38) or *Homo sapiens* GRCh38.p14 (release 50) reference genome using transcript annotations from the GENCODE consortium. Reads were deduplicated based on unique molecular identifiers (UMIs). Transcript abundances were imported into R using tximport (v1.36.1), scaled by average transcript length and library size, and summarized at the gene level.

Transcriptome data were deposited in Gene Expression Omnibus under accession number GSE316582.

### Histology

Heart and liver tissues were collected and processed as frozen OCT-embedded (4583, Sakura Finetek) or paraffin-embedded (361077E, VWR Chemicals, Avantor) sections for histological analysis. Oil Red O staining (A12989.22, Thermo Scientific Chemicals) was performed on frozen sections to assess lipid accumulation. Collagen deposition was assessed using 0.1% Picrosirius Red staining (B21693.14, Thermo Scientific Chemicals) with 0.1% Fast Green FCF (A16520.22, Thermo Scientific Chemicals) as a counterstain for non-collagenous proteins, with both dyes prepared in saturated picric acid solution (P6744, Sigma-Aldrich). Hematoxylin and eosin (H&E) staining (MHS32, Sigma-Aldrich and SL98, StatLab) was used to visualize tissue structure. Stained sections were imaged using a Leica Mica microscope with 10X and 40X water-immersion objectives or with a Leica DM6b microscope with 100X oil-immersion objectives. Three images were taken per sample at each magnification.

To visualize lipid droplets in H9c2 and AC16 cells, cells were cultured and fixed in 12-well plates with #1.5 glass-like polymer coverslip bottoms (P12-1.5P, Cellvis). Lipid droplets and nuclei were stained with 4 μM BODIPY 493/503 (D3922, Invitrogen) and 4 μg/mL Hoechst 33342 (62249, Invitrogen). Images were acquired using an inverted TCS SP8 confocal microscope (Leica Microsystems) equipped with a 63X oil-immersion objective and controlled using Leica Application Suite X (LAS X) software (v3.5.5.19976). BODIPY fluorescence was detected at 488 nm excitation and 500–652 nm emission with 0.02% laser power, while Hoechst fluorescence was detected at 405 nm excitation and 410–500 nm emission with 10% laser power. Both channels were acquired at 2048 X 2048-pixel resolution with a pinhole setting of 1 airy unit (AU). Four z-stacks were acquired per section and stitched in a 2 X 2 arrangement to generate a 2048 X 2048-pixel composite image. Z-stack images were processed as maximum z-projections and adjusted for brightness using ImageJ. Three sections were imaged per sample.

### Plasma glucose, triglyceride, cholesterol, glycerol and NEFA quantification

Blood samples were collected into EDTA-coated tubes (Sarstedt, Nümbrecht, Germany) and centrifuged at 4°C for 15 min at 12,000g. Plasma was collected and stored at −80 °C. Plasma concentrations of glucose (Glucose GOD FS 10′, DiaSys Diagnostic Systems GmbH, Holzheim, Germany), triglycerides (TG) (Liquicolor Mono), cholesterol (cholesterol FS assay, DiaSys Diagnostic Systems GmbH), and non-esterified free fatty acids (Wako Chemicals, Neuss, Germany; HR(2) Kit; Instruchemie) were determined according to manufacturers’ instructions.

### Triglyceride quantification

Triglyceride levels in heart, liver, and cell samples were measured using a SpectraMax iD3 (Molecular Devices) with GPO-PAP triglyceride colorimetric assay kit (E-BC-K261-M, Elabscience). Heart tissues were weighed and homogenized in chloroform/methanol (2:1, v/v) (194002, MP Biomedicals; A412, Fisher Chemical) using a Qiagen TissueLyser III with 5-mm stainless steel beads for two 30-s cycles at 30 Hz. The lower organic phase containing triglycerides was collected following extraction with 150 mM NaCl (S271, Fisher Chemical), mixed with chloroform/Triton X-100 (1:1, v/v) (X100, Sigma-Aldrich), and dried overnight. Dried lipid extracts were resuspended in Milli-Q water, and 10 μL was used for the assay.

Liver tissues were weighed and homogenized at a final tissue concentration of 5% in a buffer (pH 7.5) containing 250 mM sucrose (RDD023, Sigma-Aldrich), 2 mM EDTA (A15161.30, Thermo Scientific), and 10 mM Tris-HCl (BP153, Fisher Bioreagents) using the same TissueLyser III conditions. A 2 μL aliquot of the liver homogenate was used for triglyceride measurement.

Cells were lysed in buffer (pH 7.5) containing 25 mM Tris-HCl and 1 mM EDTA. Triglycerides were extracted using tert-butanol (360538, Sigma-Aldrich) and methanol, and the extracts were dried. The dried lipid extracts were resuspended in the reagent of the GPO-PAP triglyceride colorimetric assay kit and used for triglyceride measurement.

### Fatty acid profiling

Heart samples and diet pellets used in mustard oil studies 2 were homogenized in acetonitrile/water (1:1, v/v) (A998, Fisher Scientific) using a Qiagen TissueLyser III with 5-mm stainless steel beads for two 1-min cycles at 30 Hz. Following homogenization, samples were subjected to sequential acid and alkaline hydrolysis with 10% 6 N HCl (H302SK, Fisher Scientific) in acetonitrile and 10% 10 N NaOH (0583, VWR Chemicals LLC) in methanol (A452SK, Fisher Scientific). Samples were incubated at 104°C for 45 min following each hydrolysis step, with cooling to room temperature between incubations. Following hydrolysis, 6 N HCl was added to acidify the samples, and free fatty acids were extracted three times with hexane (H302SK, Fisher Scientific). The combined hexane extracts were evaporated to dryness and derivatized with 7% pentafluorobenzyl bromide (PFB-Br) (TS58220, Thermo Fisher) in acetonitrile and triethylamine (15791, Acros Organics). The derivatized samples were diluted with hexane and analyzed by gas chromatography–flame ionization detection (GC-FID). GC-FID was performed on an 8890 GC system (Agilent Technologies) equipped with a flame-ionization detector (FID), autosampler, split/splitless injector, and CP-Sil 88 column (100 m × 0.25 mm internal diameter, 0.20-μm film thickness; Agilent Technologies). Hydrogen was used as the carrier gas at a flow rate of 1 mL/min and as the FID gas at 40 mL/min, with nitrogen as the makeup gas at 30 mL/min. The injector and detector temperatures were maintained at 250°C. The GC oven temperature program was as follows: 80°C for 1 min, increased to 230°C at 2°C/min, and held for 30 min. For each analysis, 1 μL of sample was injected using a 1:100 split ratio. The oven temperature program was slightly modified from that described by Gutierrez-Oviedo et al.^23^. Individual fatty acid peaks were identified using a GLC reference standard (461C, Nu-Chek Prep Inc.) and individual standards of erucic acid (E3385, Sigma-Aldrich), oleic acid (U46A, Nu-Chek Prep Inc.), palmitic acid (76119, Sigma-Aldrich), and stearic acid (76137, Sigma-Aldrich). All standards were derivatized with PFB-Br using the same procedure as the samples.

Lipids in the test diets used in mustard oil study 1 were extracted by the Folch technique. Briefly, the lipids were extracted with a mixture of chloroform and ethanol (2:1 ratio). The addition of water gave a biphasic system, with the lipid contained in the chloroform in the lower phase. Following purification, the extracted lipids were measured gravimetrically. The isolated lipids were then saponified with methanolic NaOH and methylated with boron trifluoride to obtain methyl esters. The methyl esters were then fractionated by gas chromatography, detected by flame ionization, and quantified as a fraction of the total amount.

### PPARα Reporter Gene Assay

The human hepatocellular carcinoma cell line HepG2 was obtained from the European Collection of Cell Cultures (Salisbury, UK). Cells were cultured in antibiotic-free Dulbecco’s Modified Eagle Medium (DMEM; Merck, Darmstadt, Germany) supplemented with 10% fetal bovine serum (Biosera, Cholet, France), 1% L-glutamine, 1% non-essential amino acids, and 1% sodium pyruvate (Merck, Darmstadt, Germany).

Transient transfection reporter gene assays were performed using a firefly luciferase reporter construct containing nine GAL4 upstream activating sequences (pGL4.35[luc2P/9XGAL4UAS/Hygro], Promega, Cat. No. E1370) and an expression construct encoding the ligand-binding domain (LBD) of human PPARα fused to the GAL4 DNA-binding domain (GAL4_IgA_PPARα_pcDNA3.1(+), GenBank accession QB314767). The expression construct was generated in the pcDNA3.1(+) vector using the BamHI/XbaI cloning sites and contained the GAL4 DNA-binding domain (amino acids 1-146; NM_001184062.1), an IgA linker sequence (GCGATTCCGTCGACACCACCTACTCCCTCTCCA), and the human PPARα ligand-binding domain (amino acids 201-468; NM_005036.6), followed by a stop codon. A constitutively expressed Renilla luciferase plasmid (pRL-TK, Promega) was co-transfected as an internal control for normalization.

Cells were seeded and transfected as described previously^24^. Briefly, HepG2 cells were seeded into 48-well plates at a density of 6 × 10^4^ cells/well and cultured overnight. Cells were transfected with 150 ng/well pGL4.35[luc2P/9XGAL4UAS/Hygro] reporter plasmid, 100 ng/well GAL4_IgA_PPARα expression plasmid, and 30 ng/well pRL-TK plasmid with transfection reagent Lipofectamin 3000 (Thermo Fisher Scientific, Waltham, MA, USA). Twenty-four hours after transfection, cells were treated with the tested compounds for an additional 24 h. Firefly and Renilla luciferase activities were measured using the Dual-Luciferase® Reporter Assay System (Promega, Cat. No. E1960) according to the manufacturer’s instructions and quantified using a microplate luminometer. PPARα activity was normalized to Renilla luciferase activity and expressed relative to the corresponding vehicle control.

The PPARα agonists GW7647 and fenofibrate (Merck, Darmstadt, Germany) were dissolved in DMSO to prepare 50 mM stock solutions. Linoleic acid (Cat. No. L1376, ≥99%) and oleic acid (Cat. No. O1008, ≥99%) (Merck) were dissolved in isopropanol and conjugated overnight at 37°C with shaking in medium containing 10% bovine serum albumin (BSA; Merck), yielding 5 mM stock solutions (final isopropanol concentration 0.625%). Erucic acid (cis-13-docosenoic acid; Cat. No. E3385, Merck) was dissolved in DMSO, heated at 45°C for 10 min, and subsequently conjugated overnight at 37°C with shaking in medium containing 10% BSA to obtain a 1 mM stock solution (final DMSO concentration 0.25%). Stock solutions were further diluted in culture medium immediately before use^25^.

### Docking simulation

Molecular docking was performed using Schrödinger Maestro (v2025-4). The crystal structure of the human PPARα ligand-binding domain complexed with oleic acid (PDB: 6LX8, chain A; resolution: 1.54 Å)^26^ was prepared using Protein Preparation Wizard at a preprocessing pH of 7.4 and minimized using force-field OPLS4. Oleic, linoleic and erucic acid structures were obtained from PubChem and prepared using LigPrep with Epik at pH 7.0^27–29^. Docking was performed using Glide in extra-precision (XP) mode^30^. A common receptor grid was centred on the crystallographic oleic acid binding site (11.271, 4.609, −7.580 Å), with inner and outer box dimensions of 20 × 20 × 20 Å and 37.678 × 37.678 × 37.678 Å, respectively. Binding energies were estimated using prime molecular mechanics/generalized Born surface area (MM-GBSA), with the S-OPLS force-field option, VSGB2.1 implicit solvation and ligand optimization while keeping the receptor fixed^31^. Binding energy was calculated as the complex energy minus the receptor and ligand energies. Ligand efficiency was calculated by dividing the signed MM-GBSA binding energy by the ligand heavy-atom count. For each docking pose, the distance between the Y464 hydroxyl hydrogen and the nearest ligand carboxylate oxygen was measured and reported as mean ± standard deviation. Two-dimensional (2D) interaction diagrams were generated in Maestro, three-dimensional (3D) docking poses were visualized in PyMOL, and energy plots were prepared using GraphPad Prism v10.4.2 software (Ordinary one-way ANOVA with Dunnett’s multiple comparison test; OA vs. EA and LA).

### Transthoracic echocardiography

Transthoracic echocardiography was performed using a high-resolution micro-imaging system (Vevo F2 Systems, FUJIFILM VisualSonics) equipped with a 20–46 MHz transducer for mice. Briefly, lightly anesthetized mice (3.5–4.5% sevoflurane in oxygen, delivered using a SomnoFlo system) were placed in the supine position on a temperature-controlled heating platform to maintain their body temperature at 37 °C. Chest hair was removed from the neckline to the mid-chest. Heart rate, respiration and body temperature were monitored, and the sevoflurane concentration was adjusted accordingly. Echocardiographic images were acquired and digitally stored in cine loops for offline analysis using Vevo LAB software (FUJIFILM VisualSonics)^32^.

Parasternal short-axis M-mode tracings of the left ventricle (LV) were recorded at the level just above the papillary muscles. LV anterior wall thickness (LVAWd and LVAWs), LV internal diameter (LVIDd and LVIDs), and LV posterior wall thickness (LVPWd and LVPWs) were measured manually at end-diastole and end-systole, respectively. For each mouse, the mean of 15–18 repeated measurements per parameter was used for analysis. LV end-diastolic and end-systolic volumes (LV Vol d and LV Vol s), ejection fraction (EF), fractional shortening (FS), and corrected LV mass were calculated from the M-mode measurements using the cardiac analysis package in Vevo LAB. Corrected LV mass was obtained using the software output “LV Mass AW (Corrected)”, which applies a correction factor of 0.8 to the uncorrected anterior-wall-based LV mass estimate^33^. Relative ventricular wall thickness (RWT) was calculated as

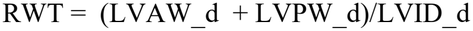

using end-diastolic measurements, and reported as a dimensionless ratio^34^.

Stroke volume (SV) was calculated as the difference between M-mode-derived LV end-diastolic and end-systolic volumes (LV Vol d and LV Vol s, respectively). Cardiac output (CO) was estimated by multiplying SV (µL) by the mean ECG-derived heart rate (beats/min) and dividing by 1000 to express CO in mL/min.

Diastolic function was evaluated with pulsed-wave Doppler and tissue Doppler techniques from an apical four-chamber view. From the pulsed-wave Doppler spectral waveforms, peak early- and late-diastolic transmitral velocities (MV E and MV A) were measured, and the MV E/A ratio was calculated. Tissue Doppler recordings were obtained at the septal mitral annulus to measure the peak early-diastolic mitral annular velocity (e′). The E/e′ ratio was calculated by dividing MV E by the absolute value of e′. For each mouse, peak mitral inflow velocities were averaged from 15–21 measurements per parameter, and mitral annular e′ velocity from 5–20 measurements. Left atrial (LA) area was measured in the apical four-chamber view at the end of ventricular systole before opening of the mitral valve, when the LA was at its largest size.

### Statistical analysis

Data are presented as mean ± SEM. Statistical analyses were performed using Student’s t-test or one-way ANOVA followed by Dunnett’s or Tukey’s post hoc test, as appropriate. Differences in body weight changes over time were analyzed using linear mixed models. Statistical significance was defined as *p* < 0.05. Transcriptomic differential expression analysis was performed using DESeq2 (v1.50.2), with *p*-values adjusted for multiple testing using the Benjamini–Hochberg method. Adaptive shrinkage (ashr) was applied to the differential expression results from mustard oil study 1 to reduce noise. Lowly expressed genes with fewer than 10 counts in at least two samples within a group were filtered using edgeR (v4.4.2) to improve statistical power. Genes with adjusted *p* < 0.05 were considered significantly differentially expressed. Functional enrichment analyses were performed using clusterProfiler (v4.19.8) and enrichplot (v1.32.0). Gene Set Enrichment Analysis (GSEA) and Over-Representation Analysis (ORA) were applied using gene sets from the Gene Ontology (GO) and Kyoto Encyclopedia of Genes and Genomes (KEGG) databases. Additional pathway enrichment analyses were performed using the enrichR web server. Results were considered significant at adjusted *p* < 0.05. All plots were generated using GraphPad Prism 11 and ggplot2 (v4.0.3).

### Data availability

All transcriptomic data have been deposited in the Gene Expression Omnibus (GEO) database under accession number GSE316582 and will be made publicly available upon publication.

## RESULTS

### Mustard oil increases lipid accumulation in the heart but not the liver

To determine if mustard oil rich in erucic acid promotes myocardial lipidosis in mice, male wild-type C57BL/6J mice were fed a high-fat diet for 20 weeks, with the primary fat source either being milk fat or mustard oil (Figure 1A). Milk fat was used as a control because of its common use, the lack of erucic acid, and its property as a mixed fat containing a large variety of fatty acids. Milk fat was predominantly composed of long-chain saturated fatty acids, whereas mustard oil had a very high content of very long-chain fatty acids, mainly in the form of erucic acid (37.6%) and 11-eicosenoic acid (4.8%) (Figure 1B, Suppl Table S2). Compared to mice fed mustard oil, mice fed milk fat showed about 11% higher food intake (Figure 1C) and gained significantly more weight (Figure 1D). While there was a trend toward higher liver weight and liver triglyceride content in the mice fed milk fat, these differences were not statistically significant (Figure 1E). Plasma glucose, triglycerides, cholesterol, non-esterified fatty acids (NEFA), and glycerol all showed a trend toward lower levels in the mice fed mustard oil, with the difference in triglycerides and NEFA reaching statistical significance (Suppl Figure 1)

**Figure 1.**
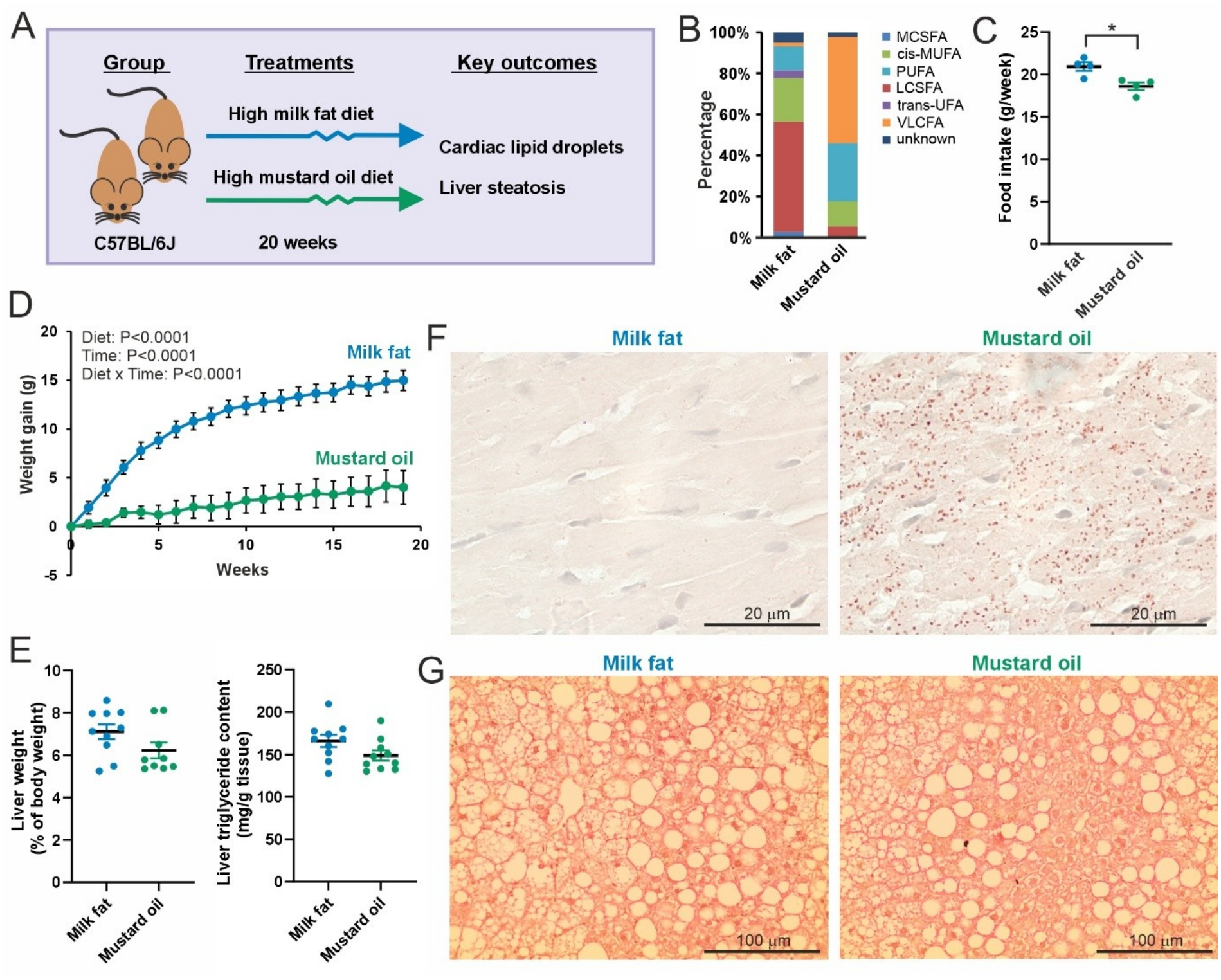
Chronic mustard oil feeding leads to myocardial lipidosis in mice. A) Overview of the design of mustard oil study 1. B) Relative fatty acid composition of the experimental diets as assessed by gas chromatography. MCSFA, medium-chain saturated fatty acids; cis-MUFA, cis-mono-unsaturated fatty acids; PUFA, poly-unsaturated fatty acids; LCSFA, long-chain saturated fatty acids; trans-UFA, trans-unsaturated fatty acids; VLCFA, very long-chain fatty acids. The individual fatty acids are presented in Table S2. C) Weekly food intake expressed per mouse. The mice were co-housed at 2-3 mice per cage. D) Weight gain after starting the high-fat diets. E) Liver weight and triglyceride content. N=10/group. F) Light microscopy of Oil Red O-stained heart samples. Objective lens 100X. G) Light microscopy of H&E-stained liver samples. Objective lens 20X. Error bars represent SEM. Differences between groups were evaluated statistically using Student’s T-test. Differences in body weight between groups over time were evaluated using a linear mixed model. *, P<0.05.

To study cardiac lipid droplets, we performed Oil Red O staining. Chronic feeding of mustard oil led to marked accumulation of lipid droplets in the heart (Figure 1F), which was observed in every single mouse (Suppl Figure 2). In contrast, chronic feeding of a diet rich in milk fat did not cause visible cardiac lipid droplet accumulation. In the liver, both milk fat and mustard oil feeding caused pronounced steatosis after 20 weeks of feeding, showing a trend toward lower hepatic triglycerides in the mustard oil group (Figure 1G). Our results thus confirm that compared to a standard high-fat diet rich in milk fat, feeding mice a diet rich in mustard oil markedly increases cardiac but not hepatic lipid accumulation.

### Cardiac lipid accumulation in mice fed mustard oil gradually declines after 2 weeks

To investigate the dynamics of myocardial lipid accumulation, we fed mice the mustard oil-rich diet for different durations (Figure 2A). Already after one day of mustard oil feeding, cardiac triglyceride levels were 4-fold higher than at baseline, which was sustained for at least 2 weeks (Figure 2B). After 12 weeks, cardiac triglyceride levels were lower than after 1-14 days of mustard oil feeding, but had not returned to baseline levels (Figure 2B). In contrast to the heart, liver triglyceride levels gradually increased with increasing duration of mustard oil feeding (Figure 2C), whereas muscle triglycerides remained unchanged (Figure 2D). None of the tissues changed in relative weight (Figure 2B-D). Visualization of the lipid droplets by Oil Red O staining confirmed the dynamic nature of the myocardial lipidosis (Figure 2E; Suppl Fig 3). These data confirm that a diet rich in mustard oil increases cardiac lipid accumulation in mice, peaking at 1-14 days and stabilizing at ∼2-fold above baseline after 2 weeks.

**Figure 2.**
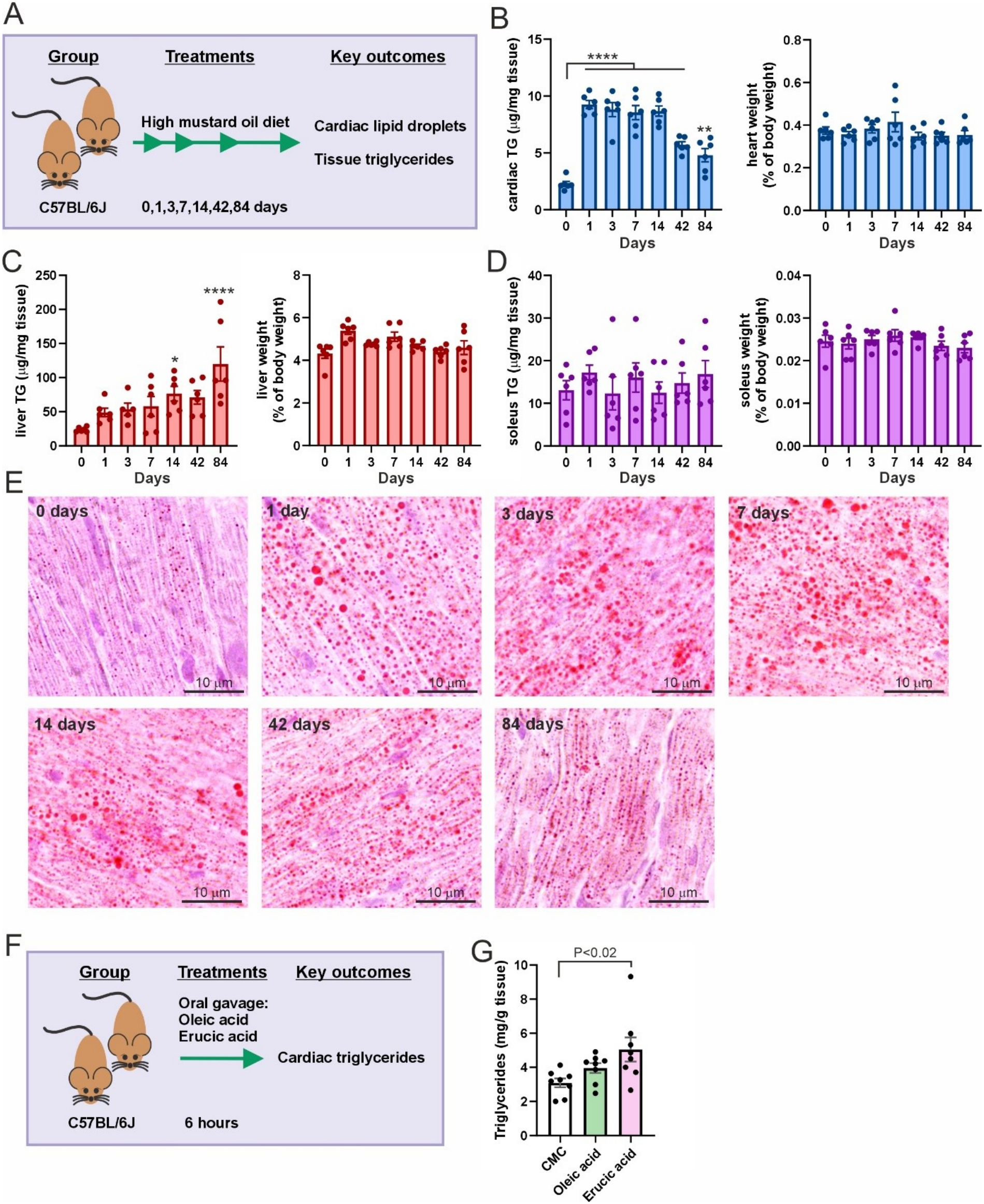
Time course of induction of myocardial lipidosis by chronic mustard oil feeding. A) Overview of the design of mustard oil study 2. B) Heart weight and triglyceride content. N= 6/group. C) Liver weight and triglyceride content. D) Soleus weight and triglyceride content. E) Light microscopy of Oil Red O and Haematoxylin-stained heart samples. Objective lens 40X. F) Overview of the design of the Mustard oil study 3. G) Heart triglyceride content. Differences between groups were evaluated statistically using one-way ANOVA followed by Dunnett’s multiple comparison test with comparison to control. ****, P<0.0001.

Although erucic acid is the most abundant fatty acid in mustard oil and absent from common fats and oils that do not promote cardiac lipidosis, strictly speaking, since mustard oil contains a mixture of fatty acids, we cannot directly attribute the lipid accumulation to erucic acid. To circumvent this limitation, we gave mice a single oral dose of erucic or oleic acid as an ethyl ester, and measured cardiac triglyceride levels 6 hours post-gavage (Figure 2F). Compared to the control, erucic acid but not oleic acid significantly increased cardiac triglycerides (Figure 2G), supporting the notion that erucic acid in mustard oil is responsible for cardiac lipid accumulation.

### Erucic acid is not more efficiently converted into triglycerides than oleic acid

In theory, multiple mechanisms may contribute to the cardiac lipidosis in mice fed mustard oil rich in erucic acid, including increased fatty acid uptake, enhanced fatty acid esterification, impaired fatty acid oxidation, and altered fatty acid signaling. First, we explored the possibility that, compared to other fatty acids, erucic acid is taken up more rapidly and/or more efficiently converted into triglycerides in cardiomyocytes. To verify this notion, rat H9c2 cells were differentiated into cardiomyocytes and treated with erucic, oleic, or palmitic acid (Figure 3A). Erucic and oleic acid similarly increased triglyceride levels, while palmitic acid caused less triglyceride accumulation (Figure 3B). Similarly, in undifferentiated H9c2 cells, triglyceride levels were consistently similar or lower in cells treated with erucic acid compared to oleic acid (Figure 3B). Also, in undifferentiated and differentiated human AC16 cells, triglyceride levels were consistently lower in erucic acid-treated cells (Figure 3C). Staining of the lipid droplets using BODIPY confirmed the quantitative triglyceride measurements (Figure 3D-G) and did not reveal a clear difference between erucic acid- and oleic acid-treated cells, whereas lipid droplets were poorly visible in palmitic acid-treated cells. Unfortunately, since no fluorescent erucic acid is available, we could not directly compare the uptake rate of erucic and oleic acid. Overall, these data indicate that H9c2 and AC16 cardiomyocytes do not take up and store erucic acid as triglycerides more efficiently than oleic acid.

**Figure 3.**
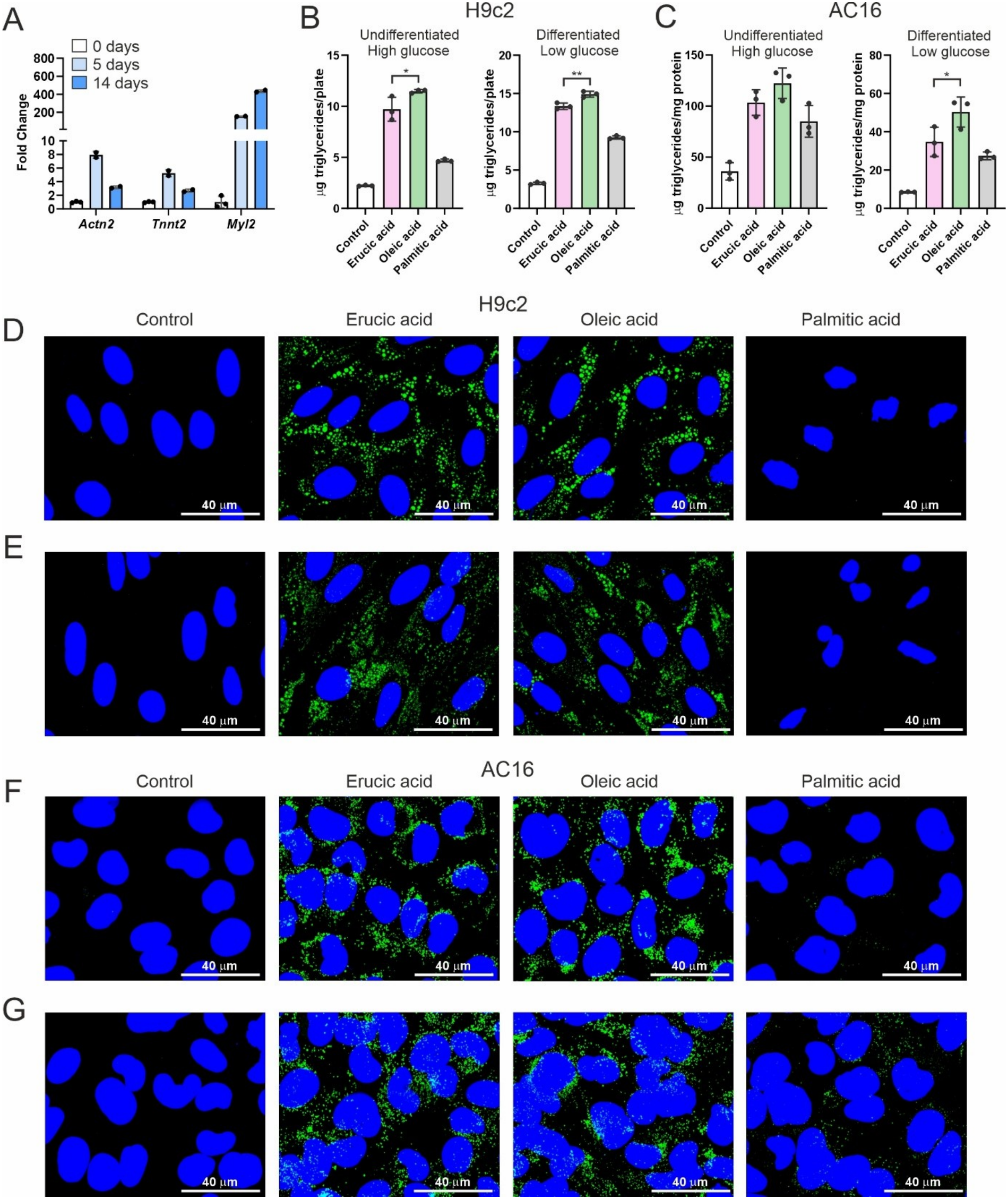
Erucic acid does not cause more pronounced lipid accumulation in cultured cardiomyocytes than oleic acid. A) Demonstration of successful differentiation of H9c2 cardiomyocytes. B) Triglyceride content in H9c2 cells treated with different types of fatty acids (500 μM, 24h). C) Triglyceride content in AC16 cells treated with different types of fatty acids (200 μM, 24h). D) Fluorescence microscopy of undifferentiated H9c2 cells treated with different types of fatty acids (500 μM, 24h, high-glucose media). E) Fluorescence microscopy of differentiated H9c2 cells treated with different types of fatty acids (500 μM, 24h, low-glucose media). F) Fluorescence microscopy of undifferentiated AC16 cells treated with different types of fatty acids (200 μM, 24h, high-glucose media). G) Fluorescence microscopy of differentiated AC16 cells treated with different types of fatty acids (200 μM, 24h, low-glucose media). Differences between erucic acid- and oleic acid-treated cells were evaluated statistically using Student’s t-test.

### Erucic acid poorly activates PPARα

PPARα is the master regulator of fatty acid oxidation and is directly activated by fatty acids. Hence, we next considered that, unlike other fatty acids, erucic acid may be a poor activator of PPARα and thus might not promote the efficient oxidation of fatty acids, leading to lipid accumulation in the heart. We used oleic acid as a control, since oleic acid is representative of several long-chain fatty acids that efficiently activate PPARα in mouse heart^35^. To examine the in vivo PPARα activation by erucic acid, we gave mice a single oral gavage of erucic or oleic acid as an ethyl ester, and, using transcriptomics, compared the cardiac gene expression changes after 6 hours with those elicited by oral gavage of the PPARα activator Wy14643 or the control. Volcano analysis showed that the genes most highly induced by oleic acid were also induced by Wy14643 and represented PPARα-target genes (Figure 4A). In contrast, erucic acid minimally induced the expression of PPARα-target genes, indicating that erucic acid is a poor PPARα activator *in vivo* (Figure 4A,B).

**Figure 4.**
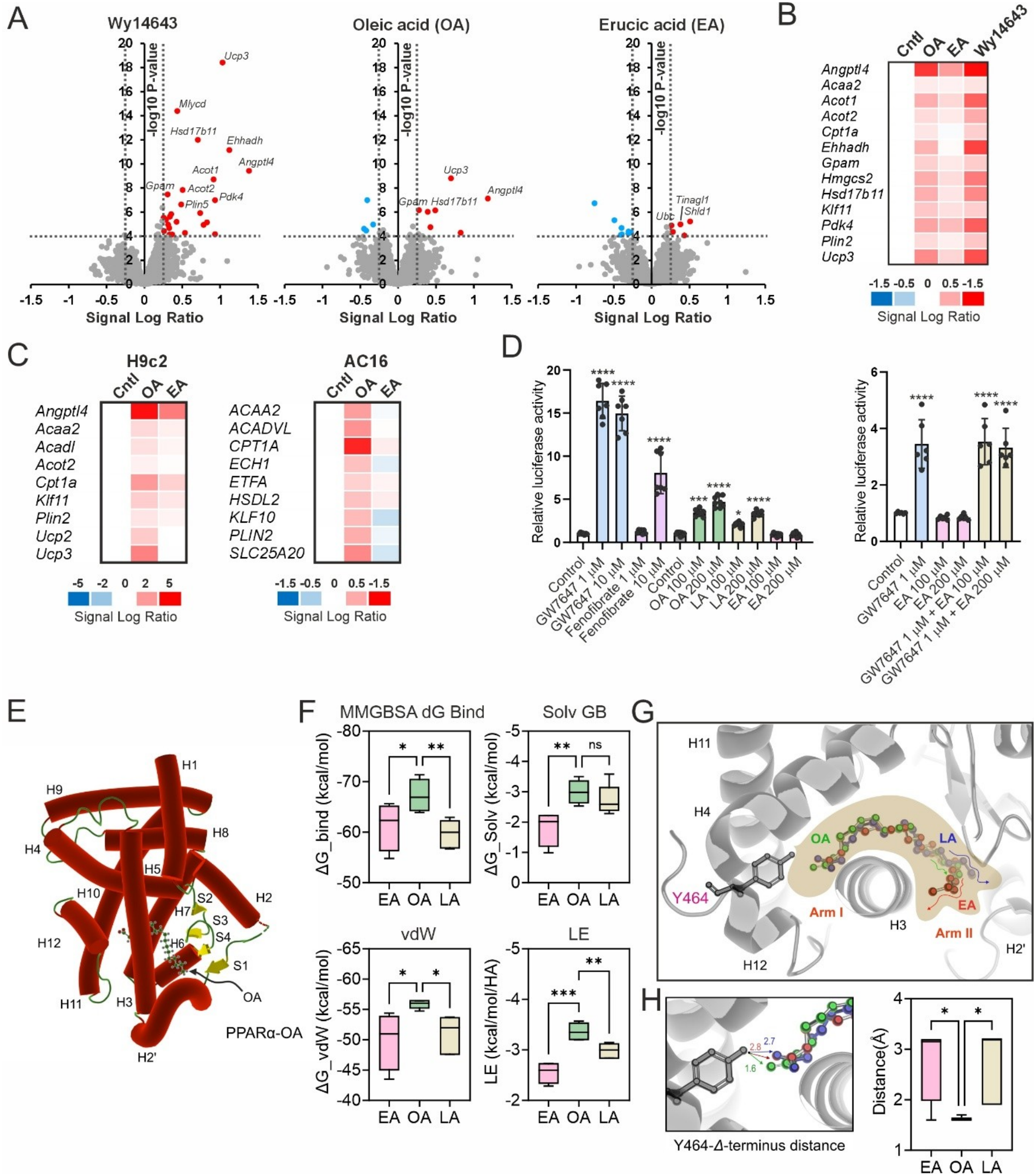
Erucic acid does not activate PPARα *in vivo* and *in vitro*. A) Volcano plots of transcriptome analysis of the hearts of mice treated with a single oral dose of fatty acid ethyl ester. B) Heatmaps showing changes in cardiac expression of selected genes in response to oral fatty acid ethyl ester or Wy14643. Genes were included if they were part of the Wikipedia overview of PPARα target genes and were significantly induced by WY14643 (Padj<0.05). C) Heatmaps showing changes in expression of selected genes in H9c2 and AC16 cells in response to oleic acid (OA) or erucic acid (EA) (H9c2: 24h, 500 μM; AC16: 24h, 500 μM). Genes were included if they were part of the Wikipedia overview of PPARα target genes and were significantly induced by oleic acid (Pa<0.05) but not erucic acid. D) Luciferase reporter assay for PPARα in HepG2 cells showing activation of PPARα by oleic and linoleic acid but not erucic acid. GW7647 and fenofibrate served as positive controls. Left panel: individual agonists. Right panel: combination of erucic acid and GW7647. All experiments were performed with appropriate vehicle controls related to the tested PPARα small-molecule agonists (DMSO 0.1%), oleic acid and linoleic acid (isopropanol 0.025%, BSA 0.4%), erucic acid (DMSO 0.05%, BSA 2%), and the combination of erucic acid with GW7647 (DMSO 0.15%, BSA 2%). E) Overall folding of the PPARα LBD in complex with OA (PDB: 6LX8). α-Helices are labeled "H" (cylinders) and β-strands are labeled "S". The bound OA ligand is shown as a highlighted ball-and-stick representation. F) Prime MM-GBSA energy decomposition for the PPARα–OA, PPARα–LA, and PPARα–EA complexes. ΔG Bind = binding free energy; ΔG Solv GB = generalized Born electrostatic solvation free energy; vdW = van der Waals energy; LE = ligand efficacy. Error bars represent standard deviations from the ensemble average. G) 3D superimposed binding modes (PPARα-OA/LA/EA) obtained by Glide docking of OA, LA, and EA into the PPARα LBD binding pocket. Residue Y464, a key hydrogen-bond (h-bond) donor/acceptor, is shown in stick representation and highlighted. H) Y464–Δ-terminus distance. Left: structural depiction of the distance measured between the Y464 side chain and the Δ-terminus (C-1 carboxyl carbon) of the bound fatty acid. Right: bar graph quantifying the Y464–Δ-terminus distance for each of the three PPARα–ligand complexes.

Similarly, in differentiated H9c2 and AC16 cardiomyocytes, PPARα-target gene expression was much more strongly induced by oleic acid than erucic acid (Figure 4C). A luciferase reporter assay confirmed the activation of PPARα by oleic and linoleic acid, but not by erucic acid (Figure 4D). Interestingly, erucic acid did not interfere with PPARα activation by GW7647, suggesting it is not a PPARα antagonist (Figure 4D). These data suggest that erucic acid poorly activates PPARα in vitro.

To further understand the interaction between oleic/erucic acid and PPARα, we performed docking studies using data from the co-crystallization of oleic acid with the human PPARα ligand-binding domain (LBD) (PDB 6LX8; Figure 4E)^26^. The PPARα LBD contains two major sub-pockets extending from a central carboxylate-binding site: Arm I, located near H12 and associated with receptor activation, and Arm II, situated between H3 and the β-sheet region^26,36^.

MM-GBSA (molecular mechanics/generalized Born surface area) analysis was used to estimate protein–ligand binding free energies. The analysis ranked binding affinity as oleic > linoleic > erucic, with the same trend observed for ligand efficiency and corresponding in vitro potency (Figure 4F).

Structural superimposition of the oleic acid-, linoleic acid-, and erucic acid-bound complexes showed that all three fatty acids share a common binding site and conserved carboxyl-anchor interactions within the PPARα LBD (Figure 4G). Oleic and linoleic acid preferentially extended into Arm I, positioning them closer to H12 and favoring receptor activation, whereas erucic acid extended into Arm II, a region associated with partial agonism or antagonism through altered receptor dynamics.

The distance between Y464 and the ligand carboxyl group further supported these differences (Figure 4H). Oleic acid exhibited the shortest distance (1.6 Å), suggesting the strongest anchoring within the conserved hydrogen-bond network formed by S280, Y314, H440, and Y464. LA (2.7 ± 0.7 Å) and erucic acid (2.8 ± 0.7 Å) showed weaker engagement. Two-dimensional interaction maps confirmed that all three fatty acids interact with the same conserved residues (Suppl Figure 4), while shorter anchoring distances correlated with more favorable MM-GBSA binding energies. Collectively, the modelling studies provide a structural explanation for the poor activation of PPARα by erucic acid.

Taken together, our data show that erucic acid marginally activates PPARα, which may contribute to the cardiac lipid accumulation in mice fed mustard oil.

### Erucic acid is not enriched disproportionately in cardiac triglycerides

*In vitro* studies have demonstrated that erucic acid is poorly oxidized in the mitochondria and requires β-oxidation in the peroxisomes^37^. Because the heart has a low density of peroxisomes, cardiac lipid accumulation may result from limited erucic acid oxidation, thereby diverting erucic acid toward triglyceride synthesis. If this is the case, erucic acid is expected to be selectively enriched in the accumulated lipids compared to the dietary lipids? This is not what we observed. After 2 days of mustard oil feeding, erucic acid contributed about 20% to the total fatty acid pool in the heart, a number that increased to 29% after 7 days and 23% after 42 days of feeding mustard oil (Figure 5A,B). By contrast, the relative erucic acid content in the mustard oil diet was 33%. Thus, even after prolonged mustard oil feeding, the relative erucic acid content in the heart did not exceed the relative erucic acid content in the diet, indicating no enrichment of erucic acid in cardiac lipids and arguing against selective storage of erucic acid in cardiac lipids. Rather, these data are consistent with erucic acid interfering with the oxidation of other fatty acids, as previously suggested^14,38,39^, thereby diverting these fatty acids toward storage.

**Figure 5.**
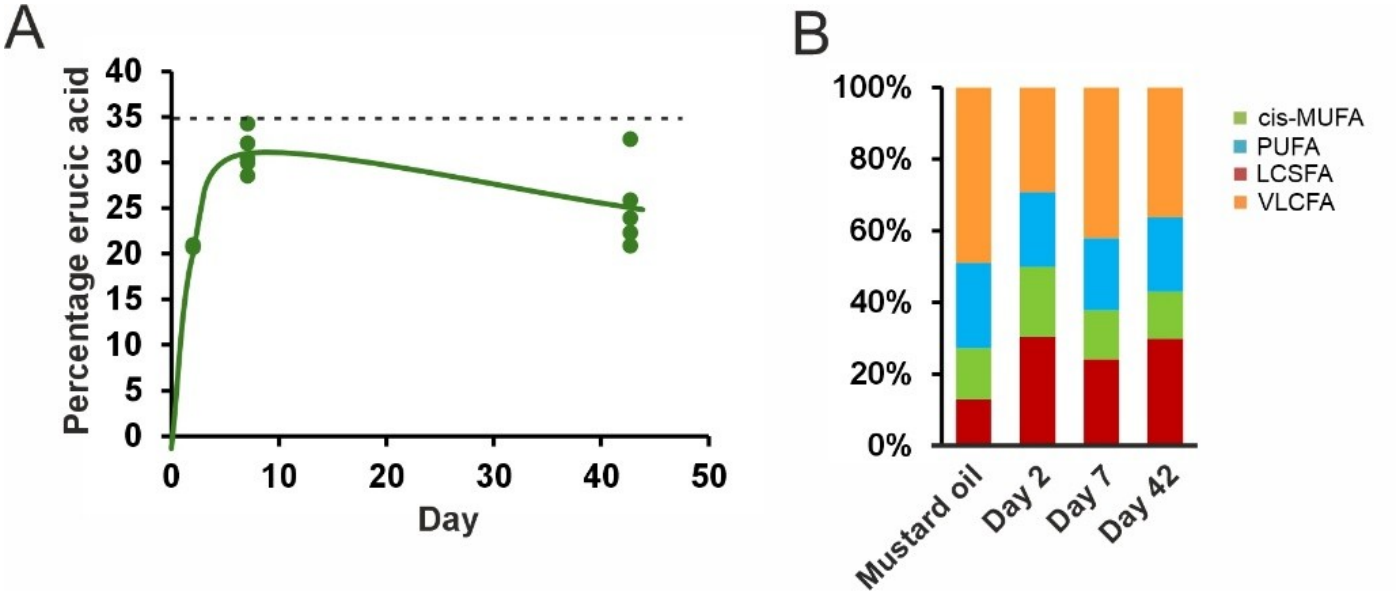
The relative erucic acid content in cardiac lipids of mice fed mustard oil does not exceed the relative erucic acid content in mustard oil. A) Percentage of erucic acid in the lipid fraction of mouse hearts after 2, 7, or 42 days of feeding a high-fat diet enriched in mustard oil (N=2-5/group). The erucic content of the diet is indicated by the dotted line. B) Average relative fatty acid composition of the diet and the mouse hearts. MUFA, cis-monounsaturated fatty acids; PUFA, polyunsaturated fatty acids; LCSFA, long-chain saturated fatty acids; trans-UFA, trans-unsaturated fatty acids; VLCFA, very long-chain fatty acids.

If cardiac lipid accumulation is caused by erucic acid’s interference with mitochondrial fatty acid oxidation, why do cardiac lipid levels gradually decline after 2 weeks? To gain insights into the adaptive changes in the heart triggered by mustard oil, we performed transcriptomics on the heart samples from the longitudinal study. Principal component analysis did not reveal clear separation of the treatment groups (Figure 6A), suggesting that the overall effect of mustard oil feeding on the cardiac transcriptome is relatively modest compared with other sources of variation. In contrast, PLS-DA revealed separation based on group, suggesting that group-associated transcriptomic differences may be present despite substantial within-group variability (Figure 6A). At 1 day, the number of differentially expressed genes (DEG) (Padj<0.05, SLR>±0.2) was 678, which dropped markedly at day 3, followed by a gradual increase in DEG at 2 weeks and 12 weeks (Figure 6B). Despite the large number of DEG at day 1, pathway analyses did not reveal regulation of specific pathways (not shown), suggesting a more general effect on cardiac gene expression linked to the dietary switch. Interestingly, after two weeks of mustard oil feeding, pathway analysis using EnrichR showed a pronounced upregulation of pathways linked to fatty acid oxidation and PPAR signaling (Figure 6C). A heatmap indicated a modest upregulation of PPARα target genes after 3 days, a more pronounced induction of PPARα targets after two weeks, and their stabilization from 2 to 12 weeks (Figure 6D). Since erucic acid is a poor PPARα activator, the progressive upregulation of PPARα target genes must be driven by the other fatty acids in mustard oil or possibly other mechanisms.

**Figure 6.**
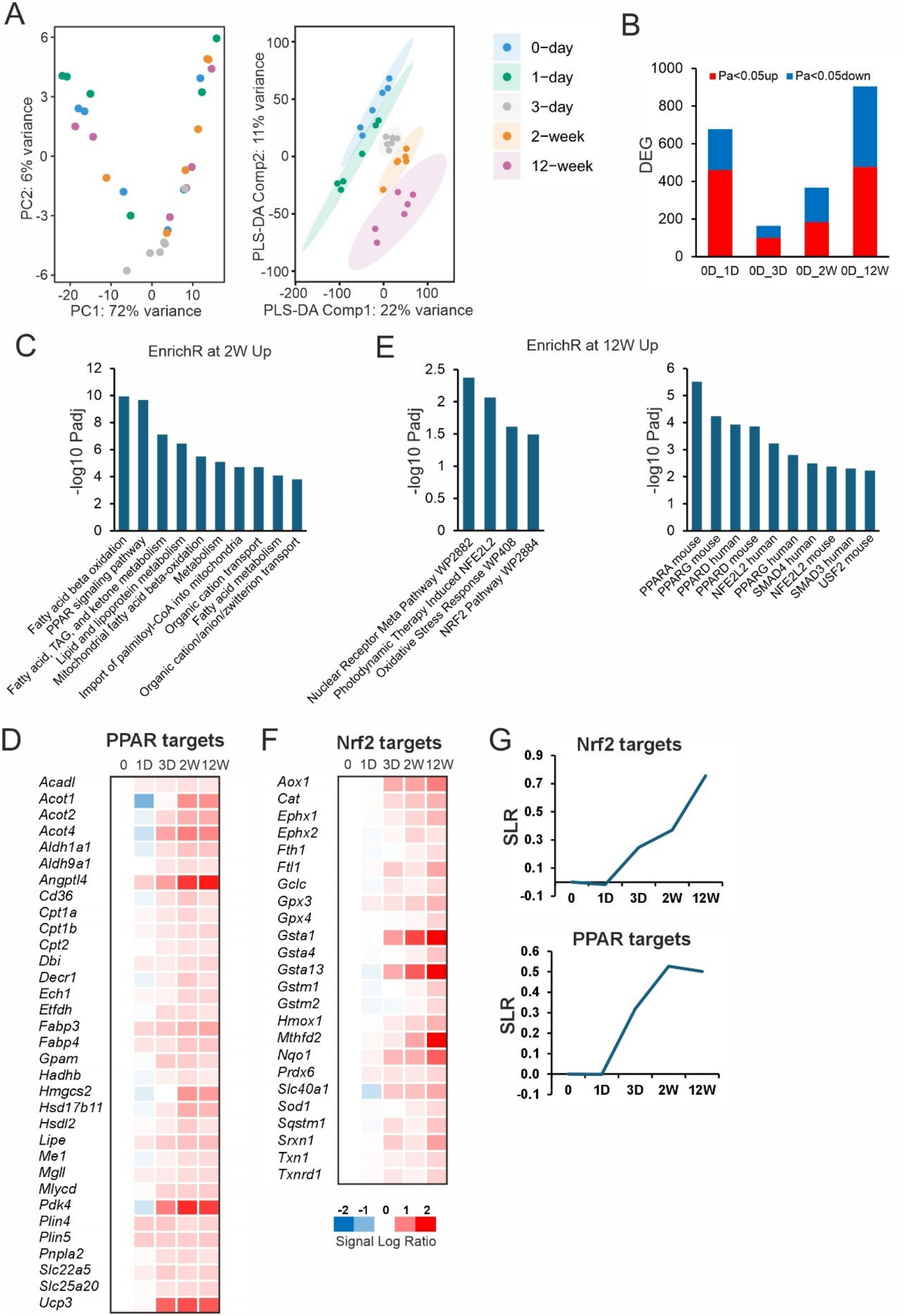
Transcriptome analysis of hearts of mice fed mustard oil for different durations. A) Principal Component Analysis (PCA) and Partial Least Squares Discriminant Analysis (PLS-DA) of transcriptome data of mice fed a high-fat diet enriched in mustard oil for different durations. N=6/group. B) Number of differentially expressed genes at specific time points based on comparison with mice at day 0 using the significance threshold Padj<0.05. C) EnrichR analysis of the 183 genes significantly upregulated by the mustard oil-rich diet at day 14 compared to day 0 (Padj<0.05, SLR>0.2). The top 10 pathways are shown (Bioplanet 2019 dataset). D) Heatmap showing time-dependent changes in the expression of genes significantly upregulated by the mustard oil-rich diet at day 14 compared to day 0 (Padj<0.05, SLR>0.2) and part of the Wikipedia overview of PPARα target genes. E) EnrichR analysis of the 200 genes significantly upregulated by the mustard oil-rich diet at week 12 compared to day 0 (Padj<0.05, top 200 ranked by SLR). Left panel: human WikiPathways 2024, Padj<0.05. Right panel: TRRUST Transcription Factors 2019, top 10 sorted by Padj. F) Heatmap showing time-dependent changes in the expression of genes significantly upregulated by the mustard oil-rich diet at week 12 compared to day 0 (Padj<0.05, SLR>0.2) and part of the list of NRF2 target genes. G) Average gene expression changes (SLR) of the genes shown in D and F.

Intriguingly, pathway analysis at 12 weeks of mustard oil feeding showed upregulation of the oxidative stress response and NRF2 pathway (Figure 6E), which are tightly linked^40^. Upstream regulator analysis further pointed to NRF2, in addition to the PPARs, as a likely transcriptional mediator (Figure 6E). A heatmap indicated the incremental upregulation of NRF2 target genes from 3 days until 12 weeks (Figure 6F). Whereas activation of fatty acid oxidation and PPAR signaling stabilized at 2 weeks, the induction of the oxidative stress response and NRF2 pathway intensified upon prolonged mustard oil feeding (Figure 6G). It is well established that elevated mitochondrial fatty acid oxidation promotes oxidative stress^41,42^. Although the data are correlative, it can be hypothesized that the induction of fatty acid oxidation and other PPAR-dependent pathways may account for the gradual decline in cardiac lipid accumulation after 2 weeks, as well as the gradual induction of oxidative stress and NRF2 pathways.

### Mustard oil feeding induced cardiac hypertrophy with abnormal systolic function

To determine if the myocardial lipidosis triggered by mustard oil feeding was associated with structural and functional changes in the heart, we repeated the mustard oil feeding and performed echocardiography after 18 weeks and molecular and histological analyses on the hearts after 20 weeks (Figure 7A). An additional control group of chow-fed mice was included. Feeding a diet rich in mustard oil increased weight gain compared to chow but decreased weight gain compared to a diet rich in milk fat (Figure 7B). Caloric intake was similar between mustard oil and milk fat groups and nearly 50% higher than in the chow group (Figure 7C). Expressed as a percentage of body weight, liver weight was significantly lower (-30%), and heart weight was significantly higher (+21%) in the mice fed mustard oil compared to those fed milk fat (Figure 7D). Vastus weight was not significantly different between the two groups (Figure 7D). As observed in the first chronic feeding study, cardiac triglyceride content was significantly higher (+25%) in the mustard oil group than in the milk fat group, whereas liver triglyceride content showed the opposite pattern (-29%) (Figure 7E).

**Figure 7.**
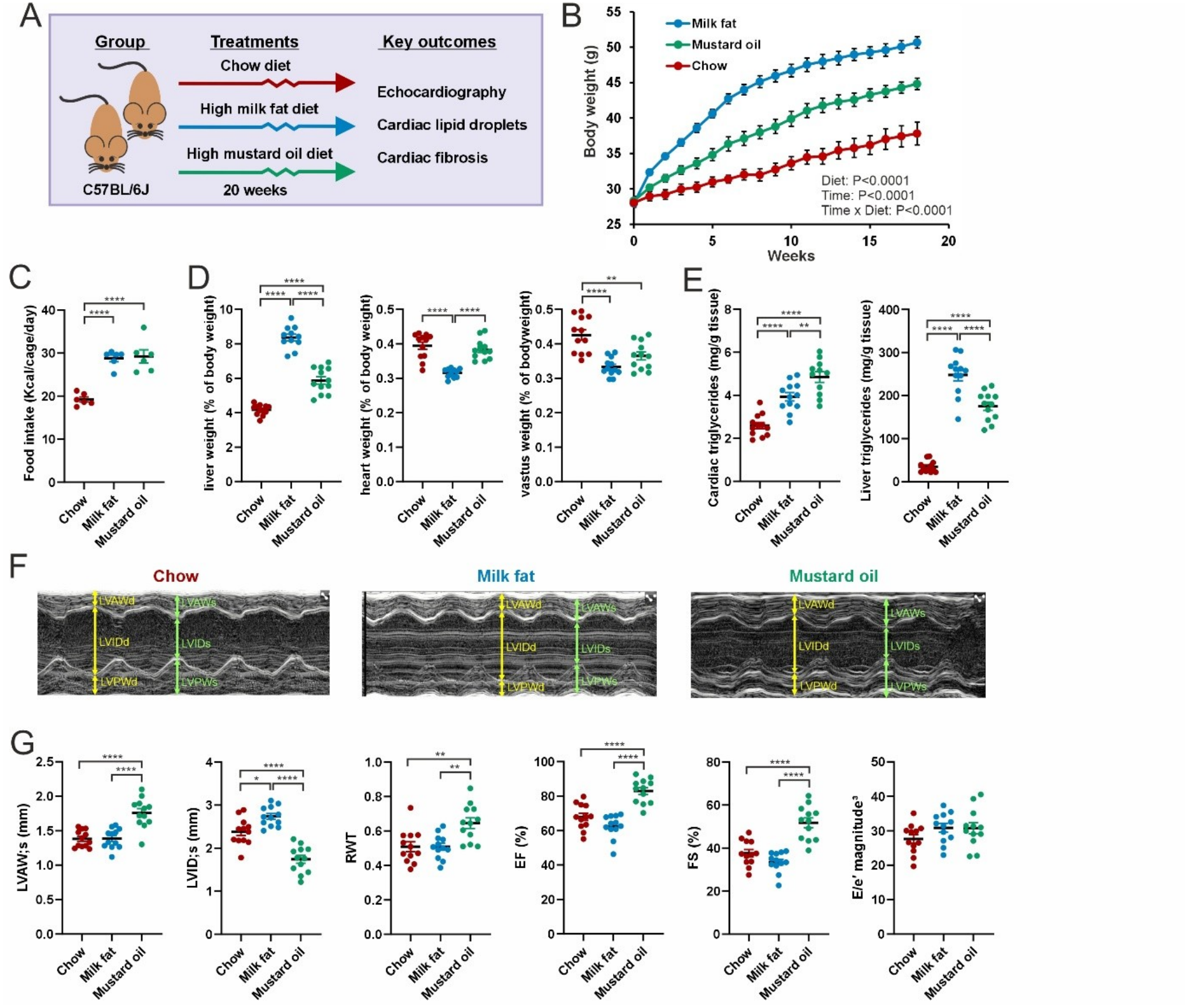
Chronic mustard oil feeding promotes ventricular hypertrophy with supranormal ejection fraction. A) Overview of the design of mustard oil study 4. B) Time course of body weight. C) Food intake in Kcal/cage per day. D) Relative weight of the heart, liver, and vastus muscle. E) Cardiac and liver triglyceride content. F) Cardiac echocardiography outcomes. G) Representative short-axis M-mode echocardiographic recordings of the mouse heart in the three experimental groups. LVAWs, Left Ventricular Anterior Wall systolic; LVIDs, Left Ventricular Internal Dimension systolic; RWT, Relative Wall Thickness; EF, Ejection Fraction. Differences between groups were evaluated statistically using one-way ANOVA followed by Tukey’s multiple comparison test. Differences in body weight between groups over time were evaluated using a linear mixed model. *, P<0.05; **, P<0.01, ***, P<0.001, ****, P<0.0001.

To determine the extent to which the myocardial lipidosis was associated with changes in cardiac structure and function, we performed echocardiography after 18 weeks of high-fat feeding. Representative short-axis M-mode echocardiographic recordings of the mouse hearts are shown in Figure 7F. Echocardiography revealed marked differences in left ventricular (LV) structure between the mustard oil and milk fat groups (Figure 7G, Table 1). Compared with the chow-fed mice, corrected left ventricular mass was significantly increased in both the mustard oil and milk fat groups (Table 1). Compared with the milk fat group, the mustard oil group exhibited significantly greater left ventricular anterior wall thickness during both systole (LVAWs, +27%) and diastole (LVAWd, +16%), and posterior wall thickness during systole (LVPWs, +25%) (Figure 7G, Table 1). Compared with the milk fat group, left ventricular internal diameter at end-systole (LVIDs) was significantly reduced by 36% in the mustard oil group, while end-diastolic diameter (LVIDd) was reduced by 12%. Relative wall thickness (RWT) was highest in the mustard oil group (0.65 ± 0.11) and 27% greater than in both the milk fat and control groups, which had similar values. Taken together, these findings indicate that mustard oil feeding induced concentric hypertrophic remodelling of the mouse heart.

**Table 1.** Echocardiographic outcomes

|  | **Chow** | **Milk fat** | **Mustard oil** | **ANOVA P-value** |
|---|---|---|---|---|
| Heart weight (mg) | 140<sup>c</sup>±14 | 163<sup>b</sup>±17 | 171<sup>a</sup>±19 | <0.0001 |
| LVM (mg) | 112<sup>b</sup>±20 | 142<sup>a</sup>±19 | 137<sup>a</sup>±29 | 0.0073 |
| LVAWs (mm) | 1.38<sup>b</sup>±0.12 | 1.39<sup>b</sup>±0.14 | 1.76<sup>a</sup>±0.21 | <0.0001 |
| LVAWd (mm) | 0.97<sup>b</sup>±0.11 | 1.02<sup>b</sup>±0.11 | 1.18<sup>a</sup>±0.17 | 0.0012 |
| LVPWs (mm) | 1.35<sup>b</sup>±.15 | 1.40<sup>b</sup>±0.12 | 1.75<sup>a</sup>±0.25 | <0.0001 |
| LVPWd (mm) | 0.94<sup>b</sup>±0.14 | 1.06<sup>ab</sup>±0.13 | 1.13<sup>a</sup>±0.21 | 0.0267 |
| LVIDs (mm) | 2.38<sup>b</sup>±0.31 | 2.74<sup>a</sup>±0.23 | 1.74<sup>c</sup>±0.31 | <0.0001 |
| LVIDd (mm) | 3.82<sup>b</sup>±0.37 | 4.12<sup>a</sup>±0.26 | 3.60<sup>b</sup>±0.19 | 0.0004 |
| LV Vol s (μL) | 20.3<sup>b</sup>±6.5 | 28.2<sup>a</sup>±5.8 | 9.4<sup>c</sup>±4.1 | <0.0001 |
| LV Vol d (μL) | 63.5<sup>b</sup>±13.9 | 75.4<sup>a</sup>±11.1 | 54.8<sup>b</sup>±6.7 | 0.0003 |
| RWT | 0.509<sup>b</sup>±0.098 | 0.508<sup>b</sup>±0.071 | 0.646<sup>a</sup>±0.107 | 0.0009 |
| EF (%) | 68.0<sup>b</sup>±7.4 | 62.4<sup>b</sup>±6.8 | 83.0<sup>a</sup>±7.0 | <0.0001 |
| FS (%) | 37.6<sup>b</sup>±5.9 | 33.5<sup>b</sup>±4.7 | 51.8<sup>a</sup>±7.9 | <0.0001 |
| E/e' ratio | 27.6<sup>a</sup>±4.3 | 30.9<sup>a</sup>±4.4 | 30.8<sup>a</sup>±5.6 | ns |
| LA (mm<sup>2</sup>) | 3.46<sup>b</sup>±0.79 | 4.54<sup>a</sup>±0.91 | 4.15<sup>ab</sup>±1.06 | 0.023 |
| MV E/A ratio | 1.56<sup>ab</sup>±0.23 | 1.46<sup>b</sup>±0.28 | 1.70<sup>a</sup>±0.17 | 0.0455 |
| MV E (mm/s) | 667<sup>b</sup>±68 | 685<sup>b</sup>±72 | 786<sup>a</sup>±53 | 0.0001 |
| MV A (mm/s) | 435<sup>a</sup>±73 | 490<sup>a</sup>±123 | 467<sup>a</sup>±65 | ns |
| CO (mL/min) | 18.2<sup>a</sup>±3.9 | 20.8<sup>a</sup>±4.4 | 19.4<sup>a</sup>±3.1 | ns |

Heart weight, Heart weight (mg); LVM, Left ventricular mass (mg); LVAWs, Left ventricular anterior wall thickness in systole (mm); LVAWd, Left ventricular anterior wall thickness in diastole (mm); LVPWs, Left ventricular posterior wall thickness in systole (mm); LVPWd, Left ventricular posterior wall thickness in diastole (mm); LVIDs, Left ventricular internal diameter in systole (mm); LVIDd, Left ventricular internal diameter in diastole (mm); LV Vol s, Left ventricular volume in systole (μL); LV Vol d, Left ventricular volume in diastole (μL); RWT, Relative wall thickness; EF, Ejection fraction (%); FS, Fractional shortening (%); E/e' ratio, Ratio of mitral inflow E-wave velocity to mitral annular e′ velocity; LA, Left Ventricular Area (mm<sup>2</sup>). MV E/A ratio, Ratio of mitral valve E-wave velocity to A-wave velocity; MV E, Mitral valve early diastolic filling velocity (E-wave) (mm/s); MV A, Mitral valve late diastolic filling velocity (A-wave) (mm/s); CO, Cardiac output (mL/min). Values are mean ± SD. Data were analyzed by one-way ANOVA followed by Tukey’s multiple comparisons test. Different superscript letters (a, b, c) indicate statistically significant differences between groups (P < 0.05), whereas groups sharing at least one superscript letter are not significantly different. ns, not significant.

For systolic function, the mustard oil group exhibited the highest ejection fraction (EF; 83%) and fractional shortening (FS; 52%). EF was approximately 33% higher, while FS was 55% higher than in the milk fat group (Figure 7G). Neither measure differed significantly between the milk fat and control groups. Although EF and FS were significantly increased in the mustard oil group, cardiac output (CO) remained comparable across the three groups, with the mustard oil group showing the lowest mean value. Regarding diastolic function, the E/e′ ratio was comparable across groups, providing no clear evidence of differences in LV filling pressure. Left atrial area was largest in the milk fat group but did not differ significantly between the mustard oil and control groups. Compared with the milk fat group, the mustard oil group exhibited a significantly higher mitral valve E/A ratio, driven by increased early mitral inflow velocity (MV E), while late mitral inflow velocity (MV A) remained unchanged. Overall, the diastolic indices did not provide consistent evidence of altered diastolic function in either dietary group. Taken together, mustard oil consumption induced a concentric hypertrophy phenotype, characterized by increased heart weight and left ventricular wall thickness, a smaller ventricular chamber, greater relative wall thickness, and abnormally elevated systolic function indices, resembling features described in human HFsnEF. In contrast, these structural and functional changes were not observed in the milk fat group.

### Effect of chronic mustard oil feeding on the cardiac transcriptome

To determine if the structural, functional, and lipid changes between mice fed mustard oil and milk fat were associated with major changes in cardiac gene expression, we performed transcriptome analysis in the two groups. Overall differences in gene expression were relatively modest (Figure 8A). Compared to the mice fed milk fat, 74 genes were upregulated, and 111 genes were downregulated in the mice fed mustard oil (Padj<0.05). Only one gene was induced more than 2-fold, which was *Gsta2* (Figure 8B). Pathways upregulated by mustard oil compared to milk fat feeding included nuclear receptor, adipogenesis, and NRF2 pathways (EnrichR) (Figure 8C). The upregulation of the NRF2 pathway was supported by the heatmap (Figure 8D). Pathways downregulated by mustard oil were mostly related to interferon signaling and the immune response/infections (Figure 8C). To verify whether the myocardial lipidosis was associated with a fibrosis expression signature, we examined the expression of all collagen genes (Figure 8E). No induction of collagen genes was observed. If anything, there was a tendency toward lower collagen gene expression in the mustard oil mice. No obvious differences were observed in H&E staining (Figure 8F) and collagen staining (Figure 8G) between the two sets of mice, suggesting the ventricular hypertrophy in the mice fed mustard oil was not accompanied by fibrosis.

**Figure 8.**
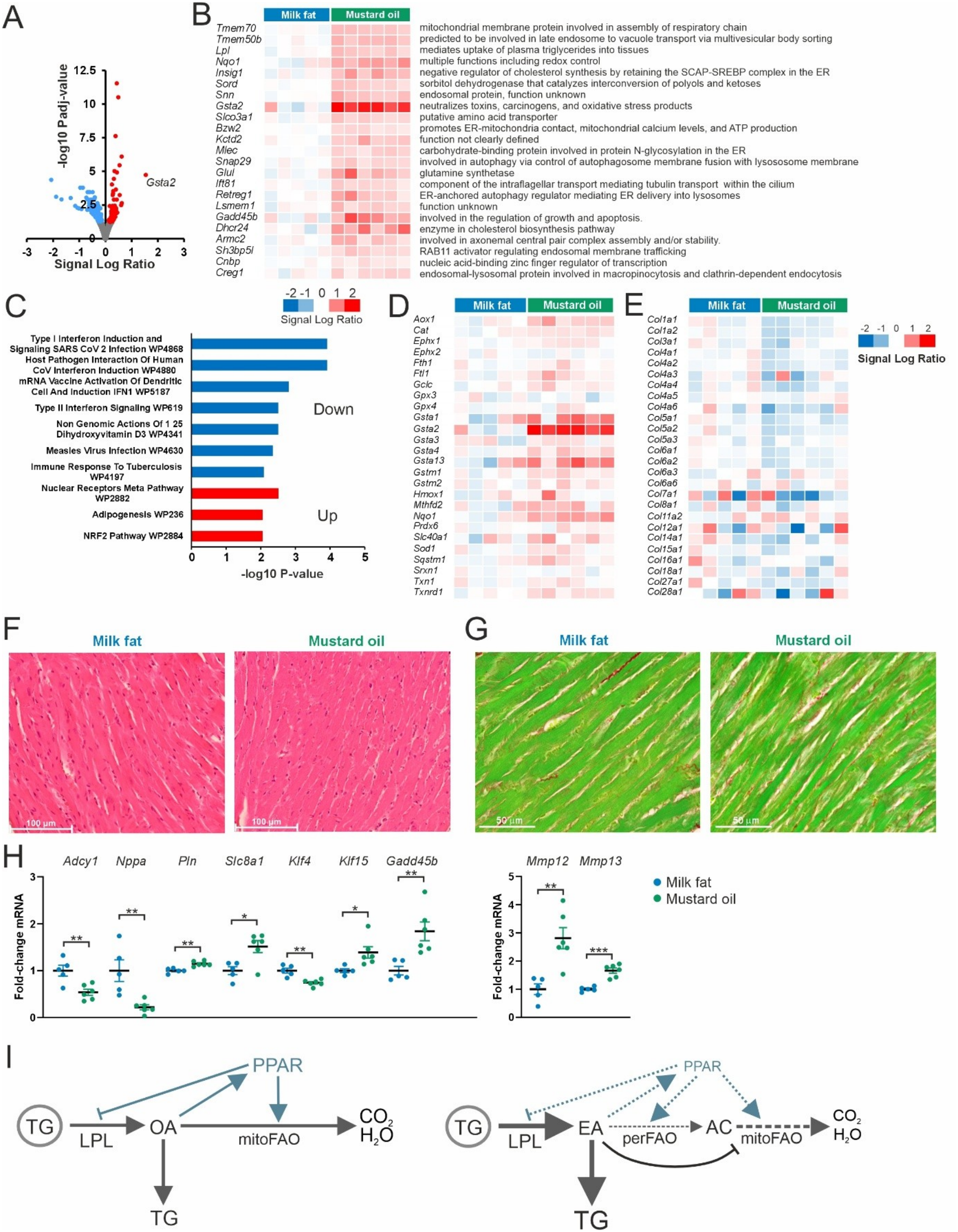
Effect of chronic mustard oil feeding on cardiac transcriptome and other cardiac parameters in mice. A) Volcano plot of cardiac transcriptome comparison between mice fed a high-fat diet enriched in milk fat or mustard oil. B) Heatmap of the 23 genes upregulated in mustard oil-fed mice (Padj<0.005). C) EnrichR analysis of the genes significantly upregulated or downregulated (Padj<0.05) in mustard oil-fed mice. Only pathways meeting the significance threshold Padj<0.01 were included. D) Heatmap showing the expression of NRF2 target genes. E) Heatmap showing the expression of collagen genes. F) H&E staining of the heart. G) Syrius red staining of the heart. H) mRNA expression (without shrinkage) of selected genes in mice fed a high-fat diet enriched in milk fat or mustard oil. Differences between groups were evaluated statistically using Student’s T-test. *, P<0.05; **, P<0.01, ***, P<0.001. I) Illustration depicting the likely mechanisms underlying the induction of myocardial lipid accumulation by erucic acid. The heart derives most of its fuel from plasma triglycerides through the action of lipoprotein lipase (LPL). Once taken up into the cardiomyocytes, fatty acids such as oleic acid (OA) are oxidized in the mitochondria to provide ATP. In addition, they serve as signaling molecules and activate PPARs, which leads to a) upregulation of the mitochondrial fatty acid oxidation machinery, b) feedback downregulation of LPL-mediated fatty acid uptake (via ANGPTL4). Through these mechanisms, intracellular levels of fatty acids are kept low, minimizing the conversion of fatty acids into triglycerides, thereby keeping cardiac triglyceride levels low. Erucic acid differs from oleic acid by a) not being able to activate PPARs, b) requiring peroxisomal fatty acid oxidation, which has very limited capacity in the heart, c) inhibiting mitochondrial uptake/oxidation of common long-chain fatty acids. Consequently, if the heart is provided with large amounts of erucic acid, fatty acid oxidation and feedback inhibition on fatty acid uptake are impaired, causing fatty acids to be diverted into triglycerides, thereby leading to myocardial lipid accumulation.

To better capture modest changes in cardiac gene expression and identify additional pathways, we repeated the analysis after excluding genes involved in fatty acid oxidation and oxidative stress. Pathway analysis of the upregulated genes identified calcium signaling in dilated cardiomyopathy as an enriched pathway (Padj = 0.01; EnrichR Elsevier Pathway Collection, not shown). We further examined seven significantly differentially expressed genes associated with cardiac hypertrophy (*Nppa*, *Pln*, *Slc8a1*, *Adcy1*, *Klf4*, *Klf15*, and *Gadd45b*; Padj < 0.05) (Figure 8H). Notably, *Nppa*, a classical marker commonly upregulated in cardiac hypertrophy^43^, was downregulated in the mustard oil group. In contrast, *Pln* and *Slc8a1*, which are involved in calcium handling and are often increased in hypertrophic hearts^44,45^, were upregulated. *Adcy1*, which is involved in cAMP signaling and has been reported to decrease during myocardial fibrosis^46^, was also downregulated. The cardioprotective genes *Klf4* and *Klf15*, which have been implicated in limiting pathological cardiac remodeling^47,48^, showed opposite expression patterns: *Klf4* was downregulated, whereas *Klf15* was upregulated. Additionally, *Gadd45b*, a stress-responsive gene with reported protective effects against cardiac hypertrophy^49^, was increased. Finally, *Mmp12* and *Mmp13*, which encode matrix metalloproteinases involved in extracellular matrix remodeling^50^, were upregulated in the mustard oil group compared to the milk fat group. Taken together, transcriptomic analysis revealed changes in the mustard oil group of a variety of genes typically altered by cardiac hypertrophy, thus supporting the distinct effect of mustard oil on the heart.

## DISCUSSION

This paper aimed to determine the impact of mustard oil rich in erucic acid on cardiac lipid accumulation and investigate the underlying mechanisms and functional consequences. To our knowledge, this is the first study showing that mustard oil promotes myocardial lipidosis in mice. We show that feeding mustard oil promotes cardiac lipid accumulation within one day, and that the cardiac lipid accumulation stabilizes upon prolonged feeding. Induction of myocardial lipidosis by mustard oil is likely due to the minimal oxidation of erucic acid in the heart, its interference with the oxidation of other fatty acids, and its inability to activate PPARα (Figure 8I). Strikingly, compared to milk fat, chronic mustard oil feeding led to cardiac remodeling consistent with a concentric hypertrophy phenotype, characterized by increased heart weight and left ventricular wall thickness, a smaller ventricular chamber, greater relative wall thickness, and abnormally elevated systolic function indices, resembling HFsnEF in humans.

### Molecular mechanism driving myocardial lipidosis

Diets rich in erucic acid promote myocardial lipidosis likely via several mechanisms. Erucic acid was found to be a poor substrate for the mitochondrial fatty-acid oxidation machinery, probably because carnitine palmitoyltransferase 1 has much lower activity toward erucyl-CoA than palmitoyl-CoA^51–53^. In addition, the mitochondrial long-chain acyl-CoA dehydrogenase system is relatively inefficient with erucyl-CoA. In contrast, ACOX1, the initiating enzyme of peroxisomal β-oxidation, readily oxidizes erucyl-CoA^54^. In the heart, however, ACOX1 levels and levels of other peroxisomal fatty acid oxidation enzymes are low, limiting the peroxisomal oxidation of erucic acid^55,56^.

If lipid accumulation is purely because of the heart’s low capacity for oxidizing erucic acid, the relative erucic acid levels in cardiac triglycerides would exceed the proportion of erucic acid in mustard oil. However, this was not observed, suggesting that there are additional mechanisms. Studies in rats showed that feeding erucic acid reduces the ability of isolated heart mitochondria to oxidize other substrates and synthesize ATP^14,16^. Studies in rat heart mitochondria showed that erucic acid interferes with the oxidation of regular long-chain fatty acids^39^, which may be mediated by several non-exclusive mechanisms. (i) Erucylcarnitine inhibits the mitochondrial oxidation of palmitylcarnitine^14,38,39^, possibly by substrate competition for long-chain acyl-CoA dehydrogenase^39^. (ii) A mitochondrial erucic acid metabolite inhibits oxidation of other long-chain fatty acids, possibly at the level of acyl-CoA dehydrogenase^14,57^. (iii) Erucyl-CoA may stimulate malonyl-CoA formation^54^. (iv) Erucic acid may sequester carnitine and reduce its availability for formation of regular long-chain acyl-CoAs. This mechanism may explain why supplemental carnitine alleviates myocardial lipidosis in rats fed mustard oil^58^. Erucylcarnitine does not seem to impair intramitochondrial long-chain acyl-CoA formation or carnitine acyltransferase activity^14,57^.

As an additional mechanism, we show using in vitro and in vivo readouts that erucic acid poorly activates PPARα. Docking studies between fatty acids and PPARα provided structural support for the very weak activation of PPARα by erucic acid. Specifically, the docking studies suggest that erucic acid preferentially occupies Arm II, leading to limited helix 12 engagement and receptor activation. In line with our data, erucic acid failed to activate human, mouse and xenopus PPARα or PPARγ in reporter assays^59,60^. Erucic acid also bound poorly to xPPARα and γ in a competition binding assay, to all xPPARs in a co-activator binding assay, and to all hPPARs in a scintillation proximity assay^60–62^. Hence, there is convincing biochemical and *in vivo* evidence that erucic acid is a poor PPARα agonist. Conventional long-chain fatty acids promote their own metabolic clearance by activating PPARα and its downstream pathways, thereby helping to prevent intracellular fatty acid overload^60–65^. These adaptive responses include increased mitochondrial and peroxisomal fatty acid oxidation, as well as feedback inhibition of LPL-mediated fatty acid uptake. We hypothesize that, by poorly activating PPARα, erucic acid fails to induce these protective responses, resulting in reduced fatty acid catabolism and increased fatty acid uptake. The excess fatty acids are subsequently diverted toward triglyceride storage (Figure 8I).

### Differential effects of erucic acid between liver and heart

Compared to milk fat, mustard oil promoted lipid accumulation in the heart but not the liver. This is likely because of differences in peroxisomal capacity. Indeed, the total capacity of cardiac peroxisomal β-oxidation in mice is only 0.8% of the liver value when expressed per g of tissue^66^. Similarly, a meta-analysis found that the cardiac expression of enzymes involved in peroxisomal fatty acid oxidation was marginal compared to enzymes involved in mitochondrial β-oxidation or compared to the liver^55^. In addition, compared to the liver, the mouse heart exhibits a blunted transcriptional response to dietary fatty acids. Indeed, a single oral dose of unsaturated fatty acids, administered as triglycerides, only minimally induced cardiac genes involved in peroxisomal fatty acid oxidation, in contrast to the robust response in the liver^35,64^. Hence, the liver seems to be much better at upregulating fatty acid oxidative capacity to meet the demand.

### Mechanism for the gradual stabilization of myocardial lipid accumulation

A key question is why the cardiac lipid accumulation gradually stabilizes upon prolonged mustard oil feeding. Our data suggest that the gradual decline in cardiac lipid accumulation after 2 weeks may be partly explained by concurrent induction of fatty acid oxidation and other PPAR-dependent pathways. Since erucic acid is a poor PPARα activator, PPARα activation must be mediated by other fatty acids abundant in mustard oil. A role of PPARα is supported by the finding that the PPARα agonist clofibrate reduced rapeseed oil-induced cardiac lipidosis in rats by 50%^67^. The increase in oxidative capacity upon PPARα activation may preferentially enhance the oxidation of regular long-chain fatty acids, as evidenced by the relatively modest reduction in cardiac triglyceride-associated erucic acid (∼30%) compared with that of other fatty acids (∼50–65%) by clofibrate treatment^67^.

### Cardiac hypertrophy

In our study, prolonged mustard oil feeding induced concentric cardiac hypertrophy remodeling, characterized by increased left ventricular relative wall thickness and abnormally elevated EF (83%) and FS (52%). Both EF and FS were significantly higher in the mustard oil group than in the milk fat group and exceeded the reported reference ranges for healthy male C57BL/6 mice under isoflurane anesthesia (EF: 60–75%; FS: 34–35%)^32,68^. Nevertheless, cardiac output remained unchanged, suggesting that overall blood output was maintained despite the reduced ventricular chamber size. The elevated EF may reflect a greater proportion of ventricular emptying to maintain stroke volume relative to the smaller ventricular chamber volume^69–71^.

Interestingly, some cardiac phenotypes of our mouse model resemble those reported in patients with heart failure with supranormal ejection fraction (HFsnEF), including greater left ventricular hypertrophy, increased relative wall thickness (RWT > 0.42), and smaller left ventricular dimensions^72,73^. However, unlike HFsnEF patients, our mice did not exhibit overt diastolic abnormalities as measured by E/e’.

Chronic high-fat diet feeding in mice promotes cardiac hypertrophy through GSK-3β inhibition, inducing fetal cardiac genes associated with cardiomyocyte growth, including *Nppa*, *Nppb*, and *Acta1*^74,75^. High-fat feeding also induces cardiac fibrosis, accompanied by upregulation of collagen genes such as *Col1a1* and *Col3a1*^75–78^. Although mustard oil induced significantly greater cardiac enlargement and remodeling than milk fat, *Nppa* expression was reduced, while other classical fetal cardiac or collagen-related genes remained unchanged. These findings suggest that mustard oil-induced cardiac hypertrophy may involve mechanisms distinct from those underlying classical high-fat diet-induced hypertrophy. Interestingly, impaired mitochondrial fatty acid oxidation through CPT1 inhibition or CPT2 deletion promotes cardiac hypertrophy, concurrent with elevated cardiac triglyceride content^79,80^. To what extent impaired mitochondrial fatty acid oxidation and/or cardiac lipid accumulation are key intermediates in or independent correlates of the development of cardiac hypertrophy by mustard oil remains unclear. Interestingly, mustard oil increased *Klf15* and *Gadd45b* expression and reduced *Klf4* expression. These genes have been implicated in the regulation of cardiac hypertrophy and remodeling, with *Klf15* and *Gadd45b* exerting protective, antihypertrophic effects. Their increased expression may reflect an adaptive response to limit cardiac remodeling, whereas reduced *Klf4* expression may indicate diminished cardioprotective signaling^47–49^.

### Impact of mustard oil in monkeys and humans

Monkeys chronically fed a diet rich in mustard oil developed sarcoplasmic vacuolation of the ventricular myocardium, sometimes combined with myocardial fibrosis^81^. However, these observations could not be confirmed in another study^82^. In humans, erucic acid-rich mustard oil consumption has been associated with conflicting cardiac and cardiovascular outcomes. Two US cohorts linked higher circulating erucic acid levels to increased incidence of congestive heart failure over 103,676 person-years of follow-up^83^. In contrast, an Indian clinical trial found that refined mustard oil supplementation (2.9 g/day alpha-linolenic acid; erucic acid content unspecified) reduced total cardiac arrhythmias, left ventricular enlargement, and angina pectoris in patients with suspected acute myocardial infarction.^84^ Studies on broader cardiovascular outcomes have also reported conflicting findings. Mustard oil consumption was associated with higher coronary artery disease prevalence and adverse lipid profiles compared with ghee in one study^85^, but with lower ischemic heart disease risk in another^86^. Despite these mixed findings, the Lipid Association of India dietary guidelines from 2016 recommend mustard oil as a source of alpha-linolenic acid in a cardioprotective diet^87^. However, this recommendation does not take into account the potential detrimental health effects of erucic acid, the most abundant fatty acid in mustard oil.

Although there is no direct evidence that regular intake of mustard oil leads to cardiac lipid accumulation in humans, there is also no evidence suggesting that human and rodent hearts metabolize erucic acid differently. Indeed, in both humans and mice, erucic acid poorly activates PPARα, and the expression of peroxisomal β-oxidation enzymes is much lower in the heart than in the liver^55^. In the absence of such evidence, and given the observed detrimental effects of mustard oil on cardiac structure and function in mice, prohibiting its use for human consumption is a prudent public health policy.

Our study also has limitations. First, we only performed the studies in male mice. Previously, it was shown that rapeseed oil induced marked myocardial lipidosis in both male and female rats, although effects were less pronounced in the female rats^4^. It is unclear if the stimulatory effect of mustard oil on ventricular hypertrophy is also observed in female mice. Second, we only performed echocardiography after 18 weeks of mustard oil feeding. It would be of interest to study cardiac function after more prolonged feeding. Third, due to lack of availability of fluorescent erucic acid, we were unable to directly trace the uptake and storage of erucic acid.

In conclusion, we show that induction of cardiac lipidosis by mustard oil in mice is associated with ventricular hypertrophy and impaired ventricular function. Our results argue against lifting the ban on the sale of mustard oil for human consumption.

## Acknowledgements

This work was supported by Cornell University and the EU project EDCMET. The project EDCMET has received funding from the European Union’s Horizon 2020 research and innovation programme under grant agreement No. 825762. Petr Pavek is funded by the NETPHARM, project ID CZ.02.01.01/00/22_008/0004607, co-funded by the EU. Dr. Deli Zhang is supported by the Dutch Heart Foundation Dekker Senior Scientist (03-004-2024-0156). Meiwen Sun is supported by the Chinese Scholarship Council. We are grateful for the technical support of Dr. Rong Fan, Maryam Sammakia, and Navin Kasemtanakul.

## Author contributions

Conceptualization: EW, BA, PP, DZ, SK; Formal analysis: EW, MS, XS, MA, RK, BA, SK; Funding acquisition: SK; Investigation: EW, MS, XS, MA, RK, BA, SK; Methodology: EW, MS, PP, DZ, SK; Visualization: EW, SK; Writing – original draft: EW, SK; Writing – review & editing: EW, MS, PP, DZ, SK

## Declaration of generative AI and AI-assisted technologies in the manuscript preparation process

During the preparation of this work, the authors used ChatGPT or Microsoft CoPilot to search the scientific literature and improve the readability of the manuscript. After using this tool, the authors reviewed and edited the content as needed and take full responsibility for the content of the manuscript.

## Resource availability

### Lead contact

Requests for further information and resources should be directed to and will be fulfilled by the lead contact, Sander Kersten.

### Materials availability

All unique/stable reagents generated in this study are available from the lead contact with a completed materials transfer agreement.

### Data and code availability

All transcriptomics data have been deposited at GEO and will be publicly available as of the date of publication. For reviewers: data are available under accession GSE316582 and password urqtueaihbwbfqn.

Any additional information required to reanalyze the data reported in this paper is available from the lead contact upon request.

