## Supplemental Figures for "Erucic acid–rich mustard oil induces persistent cardiac lipidosis and ventricular hypertrophy with supranormal ejection fraction in mice"

Table S1: Macronutrient and ingredient composition of the high-fat diets

| | ***HFD Milk fat*** | | ***HFD Mustard oil*** | |
|---|---:|---:|---:|---:|
| **Based on formula #** | **D12451** | | **D12451** | |
| | **g%** | ***kcal%*** | **g%** | ***kcal%*** |
| Protein | 24 | 20 | 24 | 20 |
| Carbohydrate | 41 | 35 | 41 | 35 |
| Fat | 24 | 45 | 24 | 45 |
| Total | | 100 | | 100 |
| kcal/g | 4.7 | | 4.7 | |
| **Ingredient** | **g** | **kcal** | **g** | **kcal** |
| Casein, lactic | 200 | 800 | 200 | 800 |
| L-Cystine | 3 | 12 | 3 | 12 |
| Corn Starch | 72.8 | 291 | 72.8 | 291 |
| Maltodextrin 10 | 100 | 400 | 100 | 400 |
| Sucrose | 172.8 | 691 | 172.8 | 691 |
| Cellulose, BW200 | 50 | 0 | 50 | 0 |
| Soybean Oil | 25 | 225 | 25 | 225 |
| Butter fat | 177.5 | 1598 | 0 | 0 |
| Mustard oil | 0 | 0 | 177.5 | 1598 |
| Mineral Mix S10026 | 10 | 0 | 10 | 0 |
| DiCalcium Phosphate | 13 | 0 | 13 | 0 |
| Calcium Carbonate | 5.5 | 0 | 5.5 | 0 |
| Potassium Citrate | 16.5 | 0 | 16.5 | 0 |
| Vitamin Mix V10001 | 10 | 40 | 10 | 40 |
| Choline Bitartrate | 2 | 0 | 2 | 0 |
| FD&C Yellow Dye #5 | 0.025 | 0 | 0 | 0 |
| FD&C Red Dye #40 | 0 | 0 | 0 | 0 |
| FD&C Blue Dye #1 | 0.025 | 0 | 0.05 | 0 |
| **Total (grams)** | **858.15** | **4057** | **858.15** | **4057** |

Table S2: Fatty acid composition of the high-fat diets

| | ***Mustard oil*** | ***Milk fat*** |
|---|---|---|
| **C8:0** | 0.04 | 0.75 |
| **C10:0** | 0.07 | 1.99 |
| **C11:0** | 0 | 0.07 |
| **C12:0** | 0.03 | 2.62 |
| **C13:0** | 0.02 | 0.11 |
| **C14:0** | 0.13 | 8.69 |
| **C14:1** | 0.03 | 0.72 |
| **C15:0** | 0.02 | 0.98 |
| **C16:0** | 3.4 | 29.81 |
| **C16:1 n-7** | 0.22 | 1.32 |
| **C16:1 n-9** | 0.03 | 0.13 |
| **C16:2 n-4** | 0.03 | 0.03 |
| **C16:3 n-3** | 0.08 | |
| **C17:0** | 0.05 | 0.58 |
| **C18:0** | 1.59 | 10.77 |
| **C18:1 n-7** | 1.33 | 2.07 |
| **C18:1 n-9** | 10.68 | 20.41 |
| **C18:2 n-11t/9c** | 0.02 | 0.33 |
| **C18:2 n-6** | 19.34 | 10.37 |
| **C18:3 n-3** | 8.86 | 1.31 |
| **C18:3 n-6** | | 0.02 |
| **C19:0** | 0.02 | 0.08 |
| **C20:0** | 0.94 | 0.19 |
| **C20:1 n-12 or n-11** | | 0.12 |
| **C20:1 n-7** | 1.77 | 0.05 |
| **C20:1 n-9** | 4.76 | 0.08 |
| **C20:2 n-6** | 0.69 | 0.06 |
| **C20:3 n-3** | 0.13 | |
| **C20:3 n-6** | | 0.11 |
| **C20:4 n-3** | | 0.03 |
| **C20:4 n-6** | 0.03 | 0.15 |
| **C20:5 n-3** | 0.03 | 0.04 |
| **C21:0** | 0.03 | 0.03 |
| **C22:0** | 1.26 | 0.1 |
| **C22:1 n-11** | | 0.03 |
| **C22:1 n-9** | 37.64 | 0.08 |
| **C22:2 n-6** | 1.24 | |
| **C22:3 n-3** | 0.67 | 0.4 |
| **C22:4 n-6** | 0.03 | 0.26 |
| **C22:5 n-3** | 0.05 | 0.07 |
| **C22:5 n-6** | 0.01 | |
| **C22:6 n-3** | | |
| **C23:0** | 0.06 | 0.04 |
| **C24:0** | 0.73 | 0.04 |
| **C24:1 n-9** | 1.85 | |

Table S3: Wikipedia list of PPARα target genes

| | | | |
|---|---|---|---|
| *Abca1* | *Cidec* | *Hadhb* | *Tecr* |
| *Abcb4* | *Cox6b2* | *Hilpda* | *Ucp2* |
| *Abcb6* | *Cpox* | *Hmgcl* | *Vldlr* |
| *Abcc3* | *Cpt1a* | *Hmgcs2* | *Vnn1* |
| *Abcd2* | *Cpt1b* | *Hsd17b10* | |
| *Abcd3* | *Cpt2* | *Hsd17b11* | |
| *Abcg2* | *Crat* | *Hsd17b12* | |
| *Acaa1a* | *Creb3l3* | *Hsd17b4* | |
| *Acaa1b* | *Crot* | *Hsdl2* | |
| *Acaa2* | *Cyp4a10* | *Klf10* | |
| *Acacb* | *Cyp4a12a* | *Klf11* | |
| *Acad10* | *Cyp4a12b* | *Lipa* | |
| *Acad11* | *Cyp4a14* | *Lipe* | |
| *Acad12* | *Cyp4a31* | *Lipg* | |
| *Acadl* | *Cyp4a32* | *Lpcat3* | |
| *Acadm* | *Cyp4f15* | *Lpin2* | |
| *Acads* | *Cyp8b1* | *Lpl* | |
| *Acadvl* | *Dbi* | *Me1* | |
| *Acat1* | *Decr1* | *Mgll* | |
| *Acot1* | *Decr2* | *Mlycd* | |
| *Acot12* | *Dgat1* | *Mogat1* | |
| *Acot13* | *Dhrs4* | *Mttp* | |
| *Acot2* | *Ech1* | *Nceh1* | |
| *Acot3* | *Eci1* | *Pctp* | |
| *Acot4* | *Eci2* | *Pcx* | |
| *Acot5* | *Eci3* | *Pdk4* | |
| *Acot6* | *Ehhadh* | *Pecr* | |
| *Acot7* | *Elovl3* | *Pex1* | |
| *Acot8* | *Elovl5* | *Pex11a* | |
| *Acox1* | *Elovl7* | *Pex13* | |
| *Aqp3* | *Etfb* | *Pex14* | |
| *Acsl1* | *Etfb* | *Pex16* | |
| *Acsl3* | *Etfdh* | *Pex19* | |
| *Acsl4* | *Fabp1* | *Pex3* | |
| *Acsl5* | *Fabp2* | *Pex5* | |
| *Acsm3* | *Fabp3* | *Plin2* | |
| *Adtrp* | *Fabp4* | *Plin4* | |
| *Agpat2* | *Fads2* | *Plin5* | |
| *Agpat3* | *Fbp2* | *Pnpla2* | |
| *Agpat6* | *Fgf1* | *Ppara* | |
| *Agpat9* | *Fgf21* | *Retsat* | |
| *Alad* | *Fitm1* | *Scd1* | |
| *Aldh1a1* | *Fitm2* | *Scd2* | |
| *Aldh3a2* | *G0s2* | *Slc16a1* | |
| *Aldh9a1* | *Galnt2* | *Slc16a11* | |
| *Angptl4* | *Gpam* | *Slc22a5* | |
| *Apoa2* | *Gpd1* | *Slc25a10* | |
| *Aqp3* | *Gpd2* | *Slc25a20* | |
| *Bbox1* | *Gk* | *Slc25a42* | |
| *Bdh1* | *Gys2* | *Slc25a47* | |
| *Cd36* | *Hacl1* | *Slc27a1* | |
| *Ces1d* | *Hadh* | *Slc27a2* | |
| *Cidea* | *Hadha* | *Slc27a4* | |

Table S4. List of NRF2 target genes

*Abcc2*
*Abcc3*
*Adh7*
*Akr1a1*
*Akr1b1*
*Akr1b8*
*Aldh3a1*
*Aox1*
*Atf3*
*Atf4*
*Atf5*
*Blvrb*
*Cat*
*Cyp2a5*
*Ephx1*
*Ephx2*
*Esd*
*Fech*
*Fth1*
*Ftl1*
*G6pdx*
*Gclc*
*Gclm*
*Gpx2*
*Gpx3*
*Gpx4*
*Gpx6*
*Gpx8*
*Gsr*
*Gsta1*
*Gsta2*
*Gsta3*
*Gsta5*
*Gsta13*
*Gstp1*
*Hmox1*
*Mt1*
*Mt2*
*Mthfd2*
*Nqo1*
*Nrf1*
*Pgd*
*Prdx1*
*Serpina1*
*Slc40a1*
*Slc7a11*
*Slpi*
*Sod1*
*Sod3*
*Sqstm1*
*Srxn1*
*Sult3a1*
*Txn1*
*Txnip*
*Txnrd1*

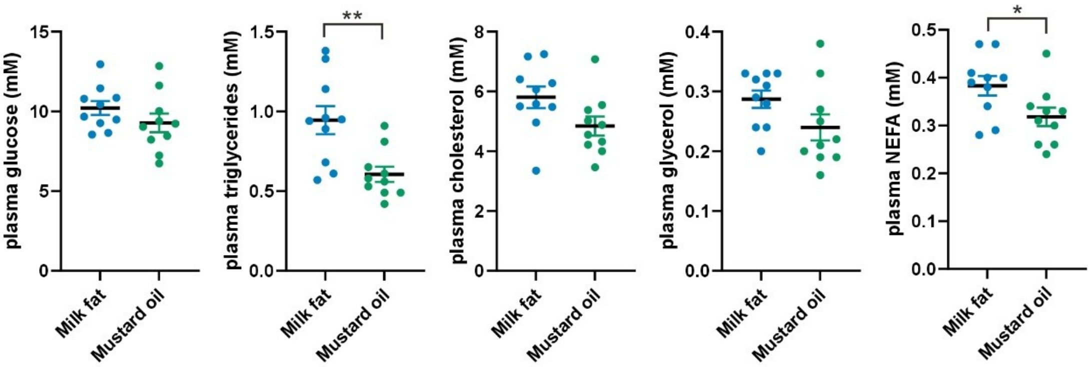

Supplemental figure 1. Plasma parameters in the mustard oil study 1. Error bars represent SEM. Differences between groups were evaluated statistically using Student’s t-test. *, $P<0.05$; **, $P<0.01$.

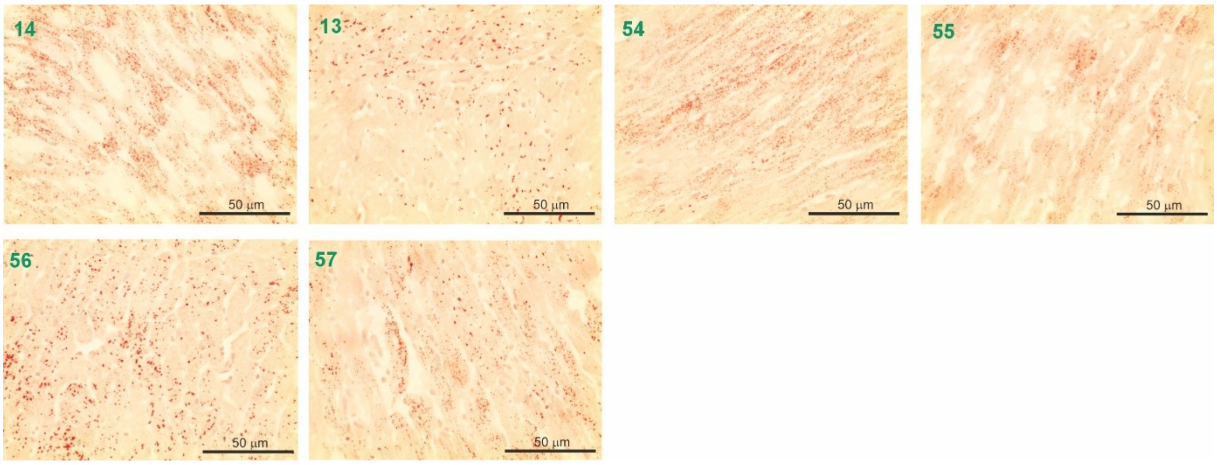

Supplemental figure 2. Light microscopy images of Oil Red O-stained heart sections from mice fed a mustard oil diet in mustard oil study 1. Objective lens 40X.

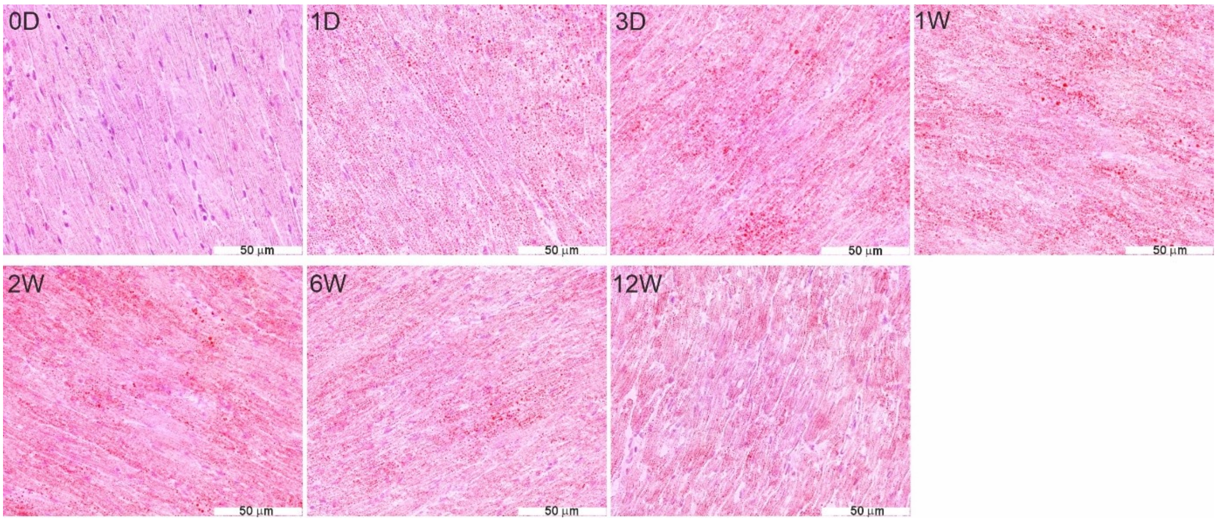

Supplemental figure 3. Light microscopy of Oil Red O and Haematoxylin-stained heart samples in the mustard oil study 2. Objective lens 40X.

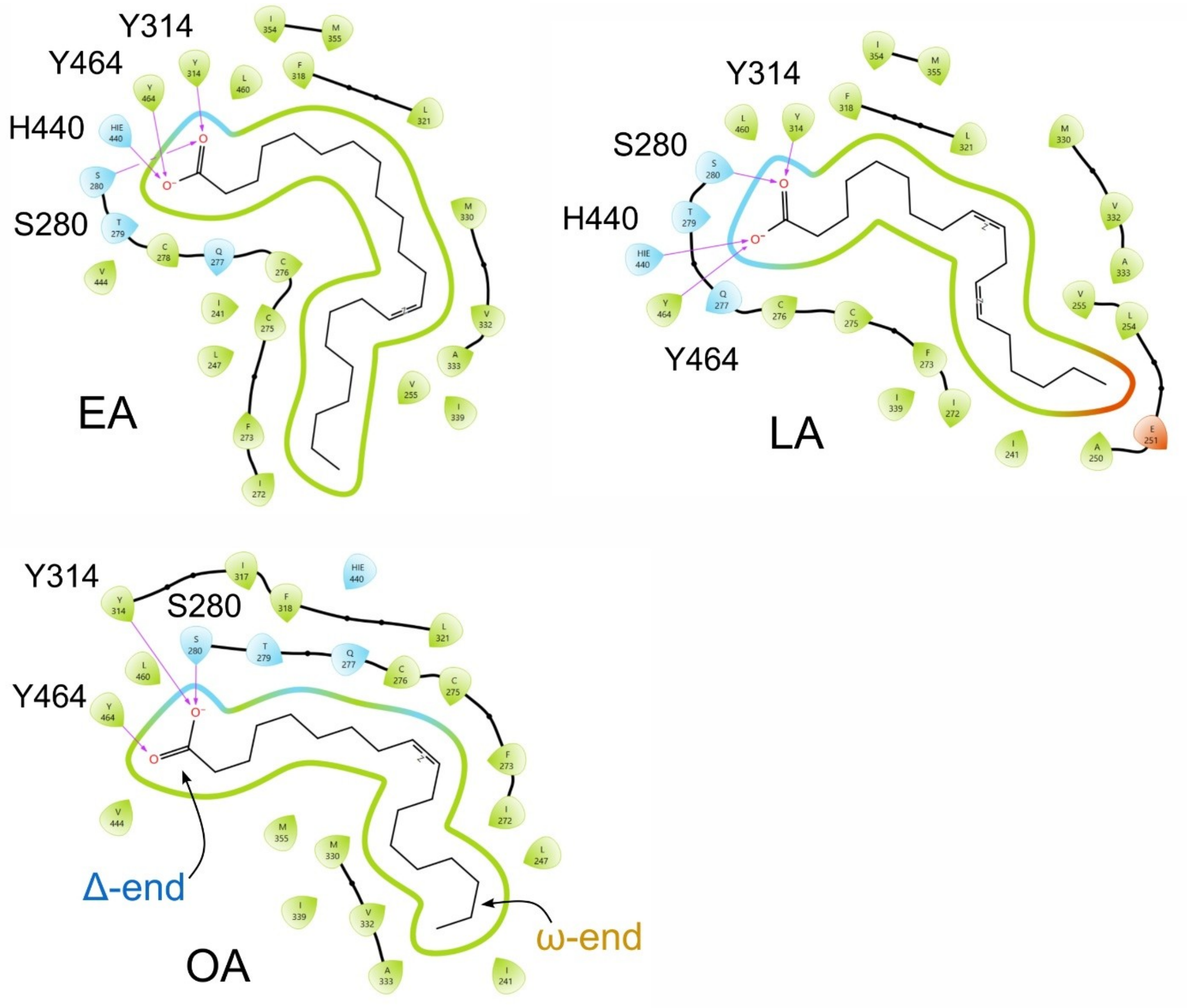

Supplemental figure 4. 2D ligand interaction diagrams for oleic acid (OA), linoleic acid (LA), and erucic acid (EA) bound to PPARα. H-bond-forming residues are highlighted.
